# Small-molecule translation initiation inhibitors as chemical probes to study the eIF4E-regulated translatome in BRAF^V600E^ melanoma cells

**DOI:** 10.64898/2026.12.14.773867

**Authors:** Rachel L. O’Rourke, Cristián F. Valls, Brandon J. C. Klein, Marc E. Dean, Anwesha Dasgupta, Jim Clauwaert, Amanda Falzetta, Julianna Nichols, John R. Prensner, Amanda L. Garner

## Abstract

Translation dysregulation enables dynamic changes in the proteome that drive hallmarks of cancer. Translation initiation is governed by the mRNA cap-binding protein, eukaryotic translation initiation factor 4E (eIF4E), which is overexpressed in cancers and drives oncogenic transformation. eIF4E is established as an attractive but challenging therapeutic target, and multiple strategies have been employed to inhibit eIF4E through direct and indirect mechanisms. Using ribosome sequencing, we investigated how directly and indirectly modulating eIF4E activity effected translation regulation using newly developed m^7^GpppX cap-competitive inhibitors and the MNK1/2 inhibitor eFT-508. We uncovered a diverse array of genes in BRAF^V600E^ melanoma cells whose translation is hindered by inhibition of eIF4E, including those that impact cell migration, differentiation, development, and key oncogenic signaling pathways. Through our analyses, we demonstrate how these inhibitors serve as useful chemical probes for interrogating the effects of eIF4E on translation of oncogenic pathways and providing insights for future therapeutic applications.

**GRAPHICAL ABSTRACT:** 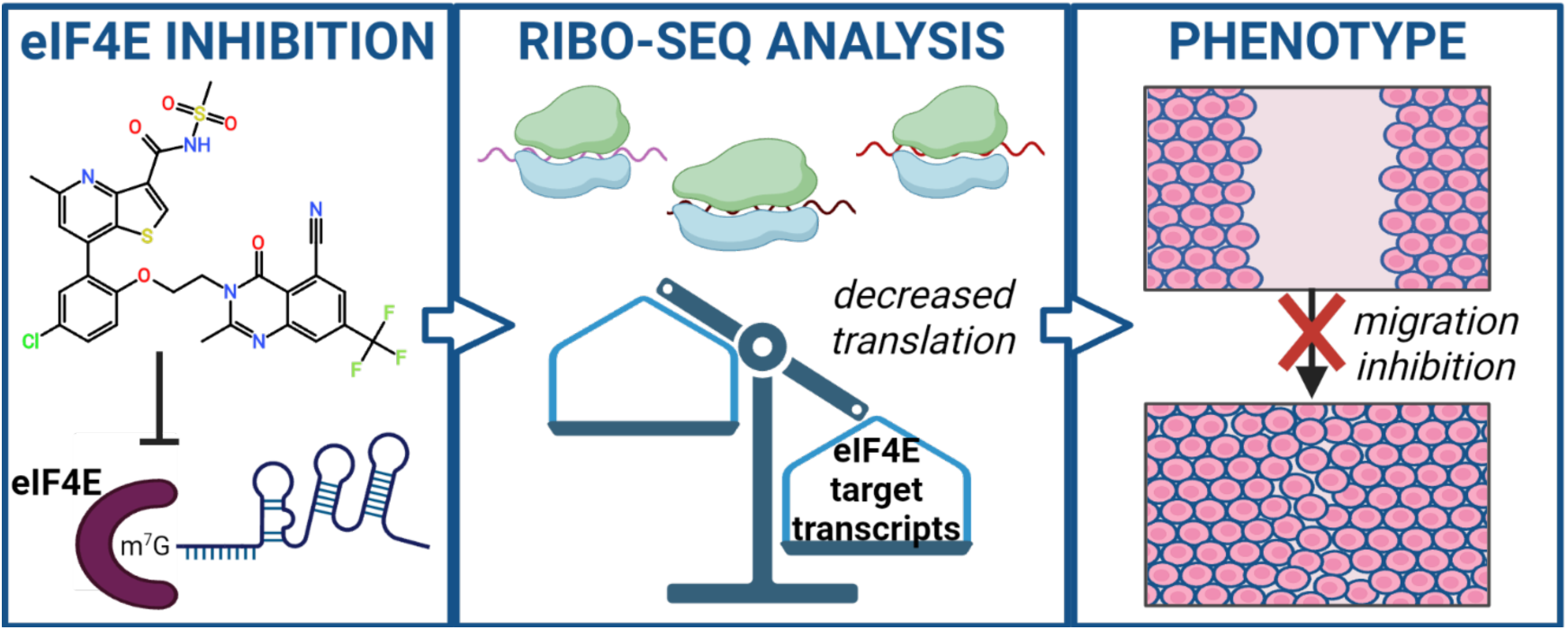

## INTRODUCTION

Dysregulation of protein synthesis is a hallmark of cancer in which translation pathways are hijacked to shape oncogenic phenotypes promoting tumor growth, proliferation, and chemoresistance.(1, 2) While all cells require protein synthesis to carry out essential biological functions, cancer cells exhibit increased dependence on this process to support their rapid proliferation and survival.(2–4) Indeed, in cancer cells, mRNA and protein levels are often poorly correlated, pointing to translational control as a major driver and regulator of malignancy.(5–7)

The predominant mechanism of protein synthesis in eukaryotes is cap-dependent translation, which is governed by eukaryotic translation initiation factor 4E (eIF4E). eIF4E is an RNA-binding protein (RBP) that binds to the 7-methylguanosine cap structure (m^7^GpppX, where X is any nucleotide) at the 5’ end of mRNAs as part of the eIF4F translation initiation complex to promote ribosomal recruitment and the start of translation (Figure 1A).(1, 8) eIF4E sits at the nexus of multiple oncogenic signaling pathways, including RAS-RAF-MEK and PI3K-AKT-mTORC1 (Figure 1A), and is overexpressed in many hematological and solid malignancies.(9) eIF4E overexpression correlates with low patient survival in many cancers including melanoma, breast, prostate, head and neck, lung, pancreatic, colon, bladder, and blood cancers among others.(3, 10–14) eIF4E plays a key role in driving tumorigenesis by enhancing the translation of oncogenes that promote tumor survival and progression by both selecting transcripts for nuclear export and initiating cap-dependent translation.(1, 3, 10, 11, 14–16)

**Figure 1:**
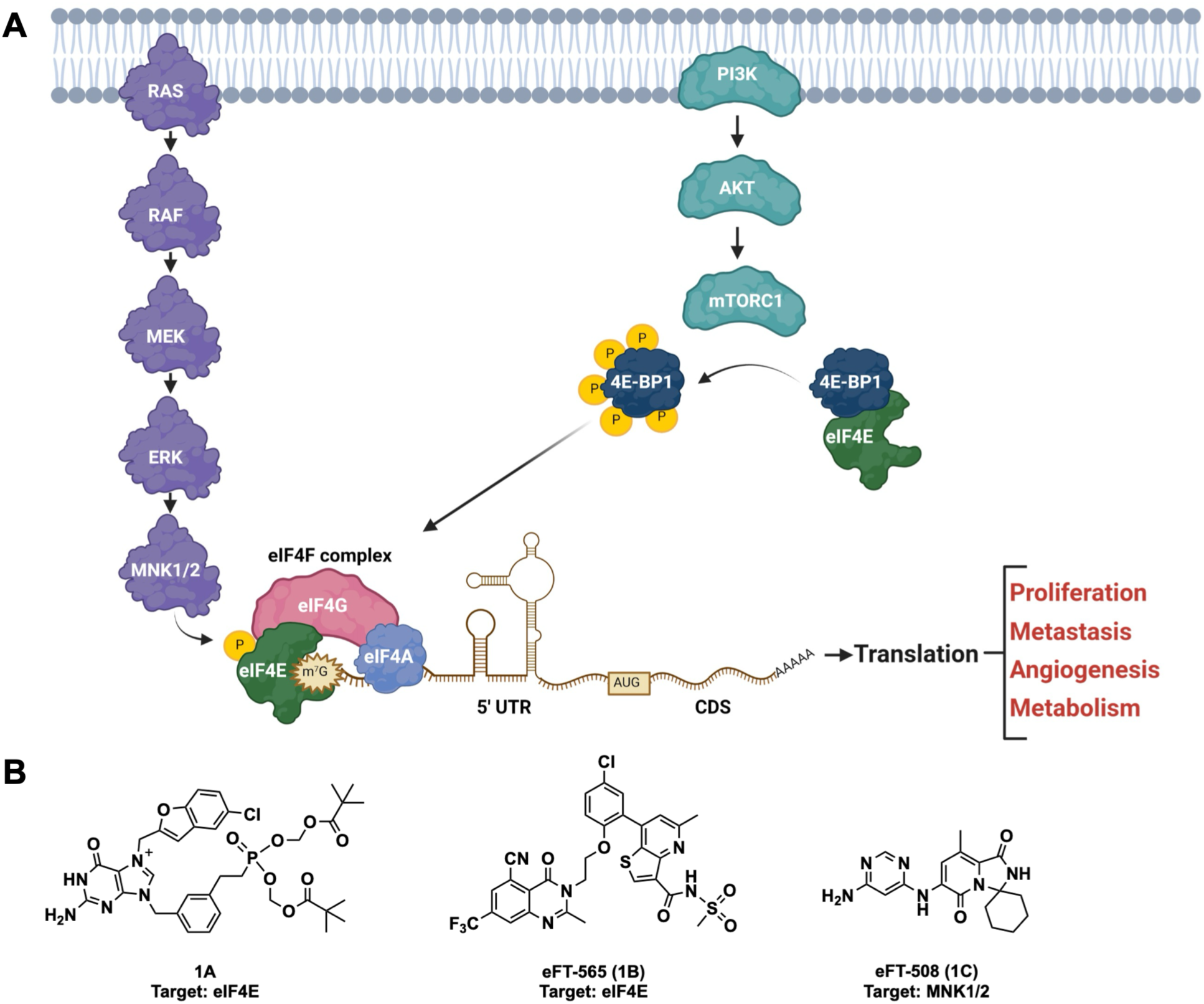
Cap-dependent translation and inhibitors. (**A**) Pathways leading to activation of cap-dependent translation and cancer-relevant phenotypic outcomes. (**B**) Structures of m^7^GpppX cap-competitive inhibitors of eIF4E (**1A** and **1B**) and an inhibitor of MNK1/2 (**1C**).

Although early studies associated eIF4E activity with transcripts containing long and highly structured 5′ untranslated regions (UTRs) like *Myc*,(17–19) more recent studies have pointed to specific 5′ UTR sequence features that impart eIF4E dependence. Using a mouse model of *eIF4E* haploinsufficiency and polysome profiling, the majority of transcripts sensitive to changes in eIF4E expression were found to contain a cytosine-enriched regulator of translation (CERT) motif that impacted their translation.(16) A similar cytosine-rich 5′ UTR cis-regulatory element was identified following profiling of a small molecule eIF4E inhibitor using a nascent protein synthesis assay.(20) Additional cap-dependent translation regulatory motifs have been discovered using inhibitors of mTOR and eIF4A (Figure 1), providing additional evidence of the specificity of cap-dependent translation initiation.(21–24) Consequently, the phenotypic consequences of modulating eIF4E activity have been shown to be diverse, including controlling reactive oxygen species during cellular transformation,(16) controlling lineage fate in prostate cancer,(20) driving metastasis of multiple tumor types,(21, 25–27) and sensitizing tumors to radiotherapy.

As eIF4E is known to play many roles in cancer, we and others have sought to develop small molecule inhibitors targeting its m^7^GpppX cap-binding site.(9) Inspired by previous efforts in the field, our group designed and characterized cap analogue prodrugs that exhibit micromolar binding to eIF4E, anti-proliferative activity in eIF4E-dependent cancer cells, and inhibit the translation of eIF4E-sensitive oncogenic transcripts (**1A** in Figure 1B).(28, 29) In addition to our prodrugs, eFFECTOR Therapeutics and Ribometrix, Inc. have disclosed small molecule eIF4E cap-binding inhibitors which deviate from the canonical cap structure and contain pyridopyrimidine and quinazolinone cores, respectively (**1B** in Figure 1B).(30–32) These inhibitors were reported to have low nanomolar binding affinity for eIF4E and exhibit anti-proliferative activity in cells at sub-micromolar concentrations.(30–32) The cap-binding inhibitor PF-07293623, developed by eFFECTOR Therapeutics and licensed to Pfizer, was recently used to show how selective inhibition of eIF4E controls lineage plasticity in prostate cancer, resensitizing prostate tumors to standard-of-care treatment through modulation of an eIF4E-specific translation program.(20) eIF4E activity is also affected via phosphorylation by MAPK-interacting kinases 1 and 2 (MNK1/2) (Figure 1A), which enhances cap-dependent translation in cancer and is essential for tumorigenesis, albeit through less well-understood mechanisms.(10, 26, 33, 34) Small molecule inhibitors of MNK1/2 have been developed and studied including eFT-508 (tomivosertib) from eFFECTOR Therapeutics (**1C** in Figure 1B).(27, 35, 36) While no MNK1/2 inhibitors have yet been approved due to low long-term efficacy in cancer patients,(37) these compounds exhibit a unique phenotype in comparison to cap-competitive eIF4E inhibitors as MNK1/2-targeted agents do not exhibit anti-proliferative effects but function in immune checkpoint control.(27, 36, 38) The mechanisms driving these differing phenotypic outcomes remain unknown but point to context-dependent effects mediating precise translational control programs.

Despite significant research devoted towards investigating eIF4E-mediated translational control, a lack of understanding their specific downstream effects remains a gap in the field. Using mechanistically distinct eIF4E inhibitors, we sought to perform a comparative analysis of how differential eIF4E regulation affects translation in a cancer cell line known to exhibit sensitivity to cap-dependent translation modulation, the BRAF^V600E^ melanoma cell line A2058.(39–41) By comparing eIF4E inhibitors targeting the m^7^GpppX cap-binding site and its phosphorylation, in this report we detail the distinct pools of differentially regulated transcripts and the downstream phenotypic consequences of translation inhibition in A2058 cells. Uncovering the mechanisms of action of these mechanistically distinct and differentially potent inhibitors is essential for deploying eIF4E-modulating agents for precision cancer therapies.

## MATERIALS AND METHODS

### General cell culture

A2058, A375, and MIA-PaCa-2 cells were cultured in Dulbecco’s Modified Eagle Medium (DMEM) supplemented with 10% fetal bovine serum and 2 mM L-glutamine. SKMEL2 cells were grown in MEM, 10% FBS, 2 mM L-glutamine, 1% sodium pyruvate, and 1% non-essential amino acids. All cell lines were grown at 37 °C with 5% CO_2_ in a humidified incubator and were tested routinely for mycoplasma contamination.

### Fluorescence Polarization Assay

The eIF4E fluorescence polarization assay was performed as previously described.(29, 41) Briefly, 15 nM fluorescent probe EDA-m^7^GTP-5-FAM (Jena Biosciences, NU-824-5FM) was incubated with 125 nM His_10_-eIF4E with increasing concentrations of **1B** (0−500 nM) in 384-well non-binding low volume black microplates with sample volume of 18 μL per well. Plates were shaken for 40 min at room temperature and FP was measured on a microplate Biotek Cytation 3 reader equipped with excitation (485 ± 20 nm) and emission (528 ± 20 nm) polarization filters. eIF4E FP buffer consisted of 50 mM HEPES (pH 7.2), 100 mM KCl, 0.5 mM EDTA, 1 mM DTT, 0.0025% Tween 20 and 0.05 mg/mL BSA. Data was processed and plotted in GraphPad Prism.

### CellTiter-Glo Assay

The CellTiter-Glo assay was performed as previously described.(29, 41) The CellTiter-Glo^®^ assay kit was purchased from Promega and performed according to the manufacturer’s instructions. Briefly, 2,500 A2058 cells were plated in a white, 96-well tissue culture-treated plate. A375 and SKMEL2 cells were seeded at 4,000 cells per well, and MDA-MB-361 and MIA-PaCa-2 cells were seeded at 2,000 cells per well. Cells were treated with increasing concentrations of **1B** (0–20 μM) in quadruplicate and incubated for 48 h. After 48 h, the cells were lysed with 100 μL of CellTiter-Glo reagent. Total luminescence was read within 1 h using a BioTek Cytation 3 reader. Data was processed and plotted in GraphPad Prism.

### CETSA

The cellular thermal shift assay was performed as previously described.(29) Briefly, cultured HeLa cells in 15 cm dishes were trypsinized, washed with PBS, and pelleted by centrifugation. Pellets were then resuspended in PBS supplemented with protease inhibitors. Cell suspensions were freeze-thawed 3x using liquid nitrogen. The soluble fraction was separated from cell debris by centrifugation at 15,000 rpm for 25 min at 4 °C. Cell lysates were then divided and treated with negative control (DMSO), positive control (m^7^GMP), or 10 μM **1B**. After 1 h incubation at room temperature, lysates were divided into 90 μL aliquots and heated to 42, 49, or 52 °C for 3 min, followed by cooling to 20 °C for 3 min. Heated lysates were centrifuged at 15,000 rpm for 25 min at 4 °C to separate soluble fractions from precipitates. Supernatants were transferred to new tubes and analyzed by Western blot.

### SUnSET Assay

The surface sensing of translation (SUnSET) assay was performed as previously described.(42) Briefly, A2058 cells were seeded in 6-well plates. After 24 h, cells were treated with DMSO or increasing concentrations of **1B** for 6 h. 30 min prior to the end of treatment, cells were treated with 7.5 μg/mL puromycin. After puromycin treatment, cells were washed once with PBS and harvested in 250 μL RIPA buffer (10 mM Tris-HCl, 150 mM NaCl, 1% Triton, 1% sodium deoxycholate, 0.1% SDS, pH 7.2). Puromycin incorporation was analyzed by Western blot (PMY-2A-4S antibody).

### Cap Pulldown Assay

The cap pulldown assay was performed as previously described.(43, 44) Briefly, A2058 cells were seeded in 10 cm dishes (1 million cells per plate). After 24 h, cells were treated with inhibitors for 6 h before being harvested in 1 mL lysis buffer per plate (50 mM HEPES-KOH, 150 mM KCl, 1 mM EDTA, 2 mM DTT, 0.2% Tween 20). Lysates were homogenized with a 28G insulin syringe 5x. Soluble fractions were separated from cell debris by centrifugation at 15,000 rpm for 25 min at 4 °C. Lysates were incubated with cap resin for 1 hat 4 °C, rotating tubes end-over-end. Unbound protein was washed away 3x with lysis buffer followed by two washes with 1X Tris-buffered saline (TBS) and one wash with water. Resin was resuspended in 2X LDS and 100 mM DTT. Proteins were eluted from resin by boiling at 70 °C for 10 min. Eluted proteins were analyzed by Western blot.

### Western Blot with known eIF4E-sensitive transcripts

A2058 cells were grown in a 6-well plate to 50% confluency (about 150,000 cells per well). After 16−24 h, cells were treated with compound or DMSO control and incubated for 6 h. After 6 h, cells were harvested in 200−350 μL RIPA buffer (10 mM Tris-HCl, 150 mM NaCl, 1% Triton, 1% sodium deoxycholate, 0.1% SDS, pH 7.2) supplemented with protease inhibitors. Total protein was quantified using the BCA assay and analyzed by Western blot.

### Ribosome sequencing

Ribosome profiling was performed according to previously optimized protocols.(45) Briefly, A2058 cells were grown in 15-cm plates to 50% confluency (about 4−5 × 10^6^ cells). After 18 h, cells were treated with 45 μM **1A**, 15 μM **1B**, 1 µM **1C**, or a DMSO vehicle control for 6 h. After 6 h, cells were washed twice with ice cold PBS and harvested by scraping. The cells were centrifuged at 300 × g for 5 min at 4 °C to form pellets. The PBS was removed completely, and pellets were flash frozen on dry ice and stored at -80 °C. Pellets were then re-suspended in Polysome Lysis Buffer (20 mM Tris-HCl pH 8, 150 mM NaCl, 5 mM MgCl_2_, 1 mM DTT, 0.05% NP-40, 2 μg/mL cycloheximide, 25 U/mL Turbo DNase I) and homogenized using a 28G insulin syringe. Lysates were centrifuged for 10 min at 20,000 × g at 4 °C, and the supernatant was recovered. Total RNA concentrations were determined via NanoDrop. 100 μL of the supernatant was mixed with 300 μL TRIzol and stored at -80 °C for total RNA sequencing, while the remaining supernatant was aliquoted for downstream processing and stored at -80 °C along with nuclear pellets. Samples were then treated with RNase I (1 U per µg of RNA) for 45 min at 22 °C, and RNase I was quenched with SUPERaseIn RNase inhibitor (1 U per µL RNase I). RNA from ribosome protected fragments (RPFs) was recovered using a 1 M sucrose cushion with ultracentrifugation for 2 h at 55,000 rpm at 4 °C. Sucrose was removed, and pellets were resuspended in 400 µL TRIzol (Zymo Research). RNA was extracted from the ribosome pellets using the Zymo Direct-zol RNA miniprep kit and stored at -80 °C. The ribosome-protected RNA fragments (RPFs) were subsequently purified by running samples on a 15% polyacrylamide TBE-Urea gel for 65 min at 200 V. The gel was stained with 1X SYBR Gold, and RPFs were excised between 26nt−34nt. Excised gel bands were transferred to microcentrifuge tubes with 400 μL RNA gel extraction buffer (300 mM NaOAc pH 5.5, 1 mM EDTA, 0.25% v/v SDS) and frozen in dry ice for 30 min. Samples were thawed for at least 3 hours at room temperature with vigorous shaking. Liquid samples were then transferred to new microcentrifuge tubes with 1.5 μL Glyco-Blue and 500 μL isopropanol and precipitated overnight at -20 °C. The next morning, samples were centrifuged at 14,000 rpm at 4 °C for 45 min. Pellets were washed with 70% ethanol and centrifuged at 14,000 rpm for 10 min before air-drying the pellets. Size-selected RNA was re-suspended in RNase-free water. Ribosomal RNA was then depleted using the siTOOLS Human riboPOOLs Kit and samples were purified using the Zymo RNA Clean and Concentrator Kit. Samples were subjected to end-repair with 1X T4 PNK Buffer, 0.4 U/μL PNK enzyme, and 1 U/μL SUPERase-In RNase inhibitor for 1 h at 37 °C. End-repaired samples were cleaned up using the Zymo RNA Clean and Concentrator Kit. The end-repaired RNA was mixed with a custom pre-adenylated 3’ linker and incubated at 65 °C for 2 min. Samples were then mixed with 6.67% w/v PEG-8000, 6.67 mM DTT, 1X T4 RNL2 Truncation Buffer, 6.67 U/μL R4 RNA Ligase 2 Deletion Mutant. 0.33 U/μL T4 RNA Ligase 1, and RiboGuard RNase inhibitor, followed by a 3 h incubation at 22 °C protected from light, to ligate the linker to the end-repaired RNA in preparation for cDNA synthesis. Excess linker was enzymatically removed by incubating samples with 5’ Deadenylase and Rec J Exonuclease at 30 °C for 30 min. cDNA was generated with EpiScript RT enzyme at 50 °C for 30 min, followed by reaction cleanup with Exonuclease I at 37 °C for 30 min, RNase I/Hybridase at 55 °C for 5 min, and the Zymo Oligo Clean and Concentrator Kit. cDNA was purified by running on a 10% TBE Urea gel for 1 h at 175 V, and bands were visualized with 1X SYBR Gold staining. Bands were excised between 70−90 bp and placed in 450 µL DNA gel extraction buffer (10 mM Tris pH 8, 300 mM NaCl, 1 mM EDTA, 2% SDS), followed by flash freezing on dry ice for 30 min dialyzing for 3 h at room temperature with vigorous shaking. cDNA was precipitated overnight at -80 °C in ice cold isopropanol with 2 μL Glyco-Blue. cDNA was centrifuged at 14,000 rpm for 45 min at 4 °C. The pellet was washed once with 80% ethanol and centrifuged again for 5 min at 14,000 rpm at 4 °C. Pellets were air-dried, re-suspended in water, and cDNA was circularized with CircLigase I mix (1 M Betaine, 1X CircLigase Buffer, 2.5 mM MnCl_2_, 50 μM ATP, 5 U/μL CircLigase I) for 3 h at 60 °C and 10 min at 80 °C. Circularized cDNA was quantified with qPCR and subsequently amplified by PCR (10 μL sample, 400 nM forward primer, 400 nM reverse primer with unique barcode, Phusion HiFi master mix) for 11 or 15 cycles depending on the qPCR quantification. Amplified cDNA was purified on a 8% TBE-PAGE gel at 100 V for 65 min. Bands were visualized using SYBR Gold staining and excised between 150−160 bp. Circularized cDNA was extracted in 400 µL of DNA gel extraction buffer and precipitated overnight at -80 °C in 100% isopropanol with 2 μL Glyco-Blue. Pellets were centrifuged, washed with 80% ethanol, and re-suspended in 15 µL of 5 mM Tris pH 7.0. Final cDNA libraries were quantified by DNA Qubit and library size was confirmed using Agilent’s TapeStation D1000 ScreenTape a BioAnalyzer. Libraries were sequenced by the Advanced Genomics Core at the University of Michigan on an Illumina NovaX 10B flow cell.

### RNA sequencing

The 100 µL of supernatant stored in TRIzol was isolated and purified for bulk RNA sequencing. Briefly, 400 µL ethanol was added to the TRIzol/lysate samples, and RNA was purified using the Direct-zol RNA Mini Prep Kit (Zymo Research) following the manufacturer’s protocol. Samples were eluted in 45 µL water and quantified via NanoDrop. 500 ng total RNA was sent to the Advanced Genomics Core at the University of Michigan for poly(A) library prep and sequencing. Samples were sequenced on a partial flow cell on the NovaX 10B 300 cycle kit.

### RNA-seq and Ribo-seq Processing

Both RNA-sequencing and Ribosome profiling samples were trimmed with fastp (v0.26.0) applying default settings. RNA-sequencing reads were filtered with SortmeRNA (v4.3.7) applying default settings and mapped with STAR (v2.7.11a) applying the flags “--outMultimapperOrder Random”. Ribosome profiling reads were filtered from the samples with STAR (v2.7.11a) by mapping to a library of ribosomal, transfer, small nuclear, and small nucleolar RNA, applying the flags “seedSearchStartLmaxOverLread .5”, “--outFilterMultimapNmax 1000”, “--outFilterMismatchNmax 2” and “--outReadsUnmapped Fastx”. Filtered reads were mapped with STAR (v2.7.11a) to the human genome (GRCh38v110) with the flags “--outFilterMultimapNmax 10”, “--outMultimapperOrder Random”, “--outFilterMismatchNmax 2”, and “--seedSearchStartLmaxOverLread 0.5”. RNA-sequencing applied the value 149 and Ribosome profiling 29 with the “--sjdbOverhang” flag when creating the STAR libraries.

Read quantification was achieved through Salmon (v1.10.3) for both RNA-sequencing and Ribosome profiling. Using the reference human genome assembly (GRCh38v110), alignment-free quantification is performed applying the flags “--numBootstraps 30” and “--validateMappings” for both data types, where salmon libraries are constructed applying “--k 13” and “--k 23” for the Ribo-seq and RNA-seq data, respectively.

### Differential Expression analysis

Differential expression and differential translation efficiency analyses were performed in R using edgeR (v4.4.0) using the method developed by Clauwaert and colleagues.(46) Raw counts were consolidated into a DGEList object, filtered for low expression using filterByExpr, and normalized via the Trimmed Mean of M-values (TMM) method. Normalized log2 counts per million (logCPM) matrices were generated for quality control assessments, including Principal Component Analysis (PCA) and hierarchical clustering. Statistical modeling utilized a quasi-likelihood generalized linear model (GLM) framework. Dispersions were estimated (estimateDisp) and models were fitted (glmQLFit). Differential translation efficiency (dTE) was evaluated using the paired model incorporating both RNA-seq and Ribo-seq counts, following the contrast formula dTE = (Ribo*_x_* − RNA*_x_*) − (Ribo*_y_* − RNA*_y_*). Differential translation efficiency data was visualized using the EnhancedVolcano package in R with significant genes having a false discovery rate (FDR) < 0.05 and log fold change (LFC) < -1 for downregulated genes and > 1 for upregulated genes.

### Gene Ontology Enrichment Analysis

Gene Ontology (GO) enrichment analysis was performed using the enrichGO function from clusterProfiler, restricted to Biological Process (BP) ontology terms. The full list of expressed genes was used as the background universe. Enrichment significance was assessed using the Benjamini-Hochberg (BH) method for multiple testing correction, with adjusted p-value and q-value thresholds of 0.05. To address redundancy among enriched terms, semantic similarity between terms was calculated using the calculateSimMatrix function from the rrvgo package, employing the Relevance method with org.Hs.eg.db as the reference database. Redundant terms were clustered and summarized using reduceSimMatrix with a similarity threshold of 0.7, where the most statistically significant term within each cluster (determined by -log10 adjusted p-value) was selected as the representative parent term. Summarized GO terms were visualized as two-dimensional scatter plots using the scatterPlot function from rrvgo. Scatter plot axes represent multidimensional scaling (MDS) coordinates derived from the semantic similarity matrix, where proximity between points reflects greater semantic similarity between GO terms. All visualizations were generated using ggplot2 and ggrepel in R.

### Transcript and 5’ UTR isoform quantification

5’ UTR Isoform quantification was conducted on the fastq files from the polyadenylated library preparation performed by the University of Michigan Advanced Genomics core. Raw fastqs were adapter-trimmed with BBduk using default settings, and FastQC was run on the pre- and post-trim files to assess library quality.(47, 48) Transcript abundance was quantified using salmon with default settings, using a decoy-aware index derived from GRCh38 from GENCODE v49.(49, 50) BAM files were generated with STAR using default settings.(51) Picard was used to mark optical duplicates.(52) Samtools was used with the flags “-q 255 -f 2 -F 2060” to select uniquely mapped reads with proper pairs and discard unmapped reads and supplementary alignments.(53) 5’ UTR lengths were calculated from the GENCODE v49 GTF by comparing isoform-specific coding sequence start sites to transcription start sites in a splicing-aware manner. The most abundant isoform was then selected for each gene for the motif analysis based on Salmon calculated TPMs. Bar plots of isoform abundance were created in R using ggplot2.(54, 55) All analyses and scripts were confirmed by inspecting the outputs against the BAM files in IGV and the appropriate references.(56)

### 5’ UTR motif analysis and feature comparisons

5’ UTR sequences were converted from DNA to RNA and filtered to exclude sequences shorter than 8 nt, the minimum length required for motif analysis. Multiple E_m_ (expectation maximization) for Motif Elicitation (MEME) analysis with version 5.5.9 of the MEME browser application (57) was used to identify the GGC-repeat, CERT, and PRTE-like motifs among the most abundant isoform (highest TPM count) of each transcript and determine their enrichment in the target genes using the classic motif discovery mode. Search parameters were for a 6 – 15 nucleotide sequence with any number of repeats. Target transcripts were evaluated for the presence of the three motifs using Find Individual Motif Occurrences (FIMO). Target versus non-target mRNAs were compared for 5’ UTR length, GC content, and Gibbs free energy by the Wilcoxon two-sided test in R.

### 5’ UTR luciferase assay with qPCR normalization

5’ UTR sequences were purchased as custom gene fragments (File_S2) from Twist Bioscience and cloned into the pGL3 promoter vector (Addgene Plasmid # 212939) directly upstream of the Firefly luciferase open reading frame using HindIII and NcoI. The protocol was adapted from the method described by the Hsieh group.(58) A2058 cells were seeded in a 12-well plate at a density of 110,000 cells/well. After 24 h, cells were transfected with 1 µg Firefly plasmid per well using Lipofectamine 3000 (Thermo Fisher). 18 h after transfection, cells were treated with DMSO or 15 µM **1B**. 6 h after treatment (24 h total after transfection), media was aspirated from the wells and cells were washed once with 1X PBS. Cells were harvested by incubating with 250 µL per well of 1X TrypLE Express Enzyme (Gibco) for 3–4 min, followed by quenching with 25 µL FBS. Cells were scraped, collected into Eppendorf tubes, and pelleted at 5,000 *x*g for 10 min. Supernatant was removed, and cells were re-suspended in 1 mL PBS. 25% of the suspension was aliquoted into separate tubes for the luciferase assay, while the remaining 75% of the suspension was used for RNA isolation for RT-qPCR. All samples were pelleted once more at 5,000 *x*g for 10 min to remove PBS. Cells for the luciferase assay were re-suspended in Passive Lysis Buffer (Promega) and transferred to white 96-well plates. Chemiluminescent signal was measured using the Dual Luciferase Reporter Assay System (Promega) according to the manufacturer’s protocol. Cells retained for RNA isolation were re-suspended in buffer RLT (QIAGEN RNeasy Mini Kit) supplemented with 1% BME. Prior to RNA isolation, 2 µL ERCC RNA Spike-In Mix (Thermo Fisher) diluted 1:100 was added to each sample to control for technical variations. RNA isolation was subsequently performed using the QIAGEN RNeasy Mini Kit according to the manufacturer’s protocol. To completely remove residual plasmid DNA from the RNA samples prior to RT-qPCR, samples underwent 3 treatments with TURBO DNase at 37 °C for 30 min. DNase treatments were followed by a 0.8x SPRI bead cleanup. RNA was quantified with Quant-iT RiboGreen RNA Assay Kit (Invitrogen, Thermo Fisher Scientific, Cat# R11490) using the high range E. *coli* rRNA standard curve, and input normalized by mass. One-step RT-qPCR was run in triplicate 20 µL reactions with TaqMan™ Fast Virus 1-Step Multiplex Master Mix for qPCR (No ROX) (Applied Biosystems, Cat# 5555532) on a QuantStudio 5 Real-Time PCR System, 384-well block (Applied Biosystems, Thermo Fisher Scientific), using duplexed FAM (Firefly Luciferase) and VIC (ERCC-000002) TaqMan assays (File_S3). Cycling was 50°C for 5 min, 95 °C for 20 s, then 40 cycles of 95°C for 3 s, and 60°C for 30 s. Cq values were called with automatic per-detector thresholds. Amplification efficiency was determined from a sample pooled 2-fold dilution series run in duplex (FF_Luc 96.16%, ERCC 89.88%). No-template control (NTCs, water) signal was undetermined (n=15). No-RT control (heat inactivated master mix for 5 min at 95 °C, pools of biological replicates) amplification of FF_Luc (but not ERCC) was observed approximately 9 cycles later than samples. Inspection revealed this corresponds to an amplification bias of ∼ 0.35%, smaller than the median technical SD (∼6.6%), so no correction was applied. Firefly luciferase mRNA signal was expressed as ΔCq = Cq(FF_Luc) – Cq(ERCC).

### Wound healing assay

A2058 cells were seeded at a density of 1.5 × 10^4^ cells in each well of a 2-well culture-insert 24-well µ-plate with a polymer coverslip bottom (Ibidi 80242). After 24 hours, the cells had formed a confluent monolayer and were treated with 45 µM 1A, 2.5 µM 1B, or DMSO control. Culture inserts were removed upon treatment. Cells were imaged at 0, 24, and 36 h after treatment using differential interference contrast imaging on a Nikon Yokogawa CSU-W1 SoRa confocal microscope. Wound area was measured using the Wound Healing Size Tool plugin for ImageJ (59), and wound areas between treatment conditions were compared using Multiple Unpaired t-tests in GraphPad Prism.

### Western blotting for short-lived, pro-migratory proteins

Short-lived proteins were identified using the short-lived protein web resource developed by Jiaming Li.(60) A2058 cells were grown in 6-cm plates to 50% confluency (3.5 × 10^5^ cells). After 24 h, cells were treated with 2.5 µM 1B, 15 µM 1B or a DMSO control. After 6 h and 24 h of treatment, cells were harvested in RIPA buffer containing 1X protease inhibitor cocktail (10 µg/mL aprotinin, 5 µg/mL leupeptin, 7 µg/mL pepstatin). Lysates were sonicated twice for 6 s at 40% amplitude and cleared by centrifugation at 15,000 rpm. Total protein from the supernatant was quantified using the BCA assay. Proteins were denatured at 95 °C in 6X SDS loading dye and loaded onto 3−8% tris-acetate gels. Gels were run at 135 V for 90 min. Proteins were transferred onto 0.45-µm PVDF membranes at 10 V overnight using Towbin’s buffer. Membranes were blocked for 1 h in 5% milk in TBS-T and incubated overnight with primary antibodies. HRP-conjugated secondary antibodies were used for chemiluminescence detection. Membranes were imaged using a ChemiDoc Imaging System.

### Statistical analysis

All experiments were performed in biological triplicates. Statistical analyses were performed using GraphPad Prism or R, with specific analyses indicated in figure legends. Briefly, Multiple Unpaired t-tests were used to analyze differences in wound area measurements between DMSO and 1B treatment conditions in the wound healing assay. Features of target and non-target 5’ UTRs were compared using Wilcoxon two-sided tests.

### Reagents

#### Enzymes

HindIII-HF (New England Biolabs, NEBR0104S), NcoI (New England Biolabs, NEBR0193S), EpiScript RT Enzyme (Lucigen ERT12925K), CircLigase I (Lucigen CL4115K), T4 RNA Ligase 2 Truncated (New England Biolabs, M0242L), Turbo-DNase I (Invitrogen AM2238), T4 PNK Enzyme (New England Biolabs M0201L), T4 RNA Ligase 1 (New England Biolabs M0204S), 5’ Deadenylase (New England Biolabs M0331S), RecJF (Lucigen RJ411250), RNase I (Lucigen N6901K).

#### Antibodies

PMY-2A4 Puromycin antibody supernatant (Development Studies Hybridoma Bank), Ornithine decarboxylase 1 (Novus Biologicals, 2878R), cyclin D1 (Cell Signaling Technology, 2978), cyclin D3 (Cell Signaling Technology, 2936), Integrin alpha5 (D7B7G) Rabbit Monoclonal Antibody (Cell Signaling 98204T), LAMA1 (E4M5B) Rabbit Monoclonal Antibody (Cell Signaling 37710T), Scribble Antibody (Cell Signaling 4475), Thrombospondin 2 antibody (GT7511) (GeneTex GTX635392), Actin (C4) HRP (Santa Cruz Biotechnology, sc-47778-HRP), Anti-Rabbit IgG, HRP-linked Antibody (Cell Signaling 7074), Anti-Mouse IgG, HRP-linked Antibody (Cell Signaling 7076).

#### Plasmids

pGL3 promoter vector (Addgene Plasmid #212939)

#### Gene fragments

5’ UTR inserts were purchased as custom gene fragments from Twist Bioscience. Sequences can be found in Supplementary File S2.

#### Primers and probes

Primers and probes for the 5’ UTR luciferase assay qPCR normalization were purchased from Integrated DNA Technologies (IDT). Sequences, amplification efficiencies, and amplicon lengths can be found in Supplementary File S3.

#### Drugs

Cycloheximide (Sigma-Aldrich C4859), Puromycin Dihydrochloride (Sigma-Aldrich, P8833), eFT-508/tomivosertib (**1C**) (Ambeed A129059).

#### Kits/Other Reagents

EDA-m7GTP-5-FAM (Jena Biosciences, NU-824–5FM), CellTiter-Glo Luminescent Cell Viability (Promega, G7572), SUPERaseIn RNase inhibitor (Invitrogen AM2696), RiboGuard RNase inhibitor (Lucigen RG90910K), siTOOLS riboPOOLS, Human Ribo-Seq 12 rxn kit (Galen Laboratory Supplies, dp-K012-000042), siTOOLS riboPOOLS Human FFPE/degraded RNA 12 rxn probes (Galen Laboratory Supplies, dp-R012-000057), Phusion HiFi Master Mix (New England Biolabs M0531S), MiSeq Reagent Kit v2 (Illumina MS-102-2001), Zymo Oligo Clean & Concentrator Kit (Zymo D4060), Zymo Oligo Clean & Concentrator Kit (Zymo R1013), Zymo Direct-zol RNA miniprep kit (Zymo R2050), GlycoBlue Coprecipitant (Invitrogen AM9515), Lipofectamine 3000 (Thermo Fisher L3000008), Dual Luciferase Reporter Assay System (Promega E1960), QIAGEN RNeasy Mini Kit (QIAGEN, 74104), MagBind NGS SPRI Beads (Omega Biotek, M1378-00), Quant-iT RiboGreen RNA Assay Kit (Invitrogen, Thermo Fisher Scientific, Cat# R11490), TaqMan™ Fast Virus 1-Step Multiplex Master Mix for qPCR (No ROX): (Thermo Fisher, Cat# 5555532), ERCC RNA Spike-In Mix (Thermo Fisher, Cat# 4456740), QuantStudio 5 Real-Time PCR System, 384-well block (Applied Biosystems, Thermo Fisher Scientific), QuantStudio Design & Analysis Software v1.6.1., MicroAmp EnduraPlate Optical 384-Well Clear Reaction Plate with Barcode (Applied Biosystems, Cat# 4483285), Optical Adhesive Covers (Applied Biosystem, Cat# 4360954).

#### Cell Culture Reagents

Dulbecco’s Modification of Eagle’s Medium (DMEM) with 4.5 g/L glucose & L-glutamine without sodium pyruvate (Corning 10-017-CV), Fetal Bovine Serum, Premium Select (R&D Systems S11595), L-Glutamine (Gibco 25030-081), 1X Phosphate-Buffered Saline (PBS) pH 7.4 (Gibco 10010-023), 0.25% Tryspin-EDTA (Gibco 25200-056)

### Biological Resources

*Mammalian cells*: A2058 (ATCC CRL-3601)

*Bacterial cells*: DH5-alpha F’Iq (NEB, C2992)

### Web Sites/ Data Bases

*MEME-Suite for 5’ UTR motif analysis*: https://meme-suite.org/meme/

*Short-lived proteins database*: https://wren.hms.harvard.edu/ShortLivedProtein_public/

## RESULTS

### Characterization of the cap-competitive eIF4E inhibitor eFT-565 (1B)

eIF4E has long been considered a high-value drug target, but only recently has progress been made towards the development of cell-permeable and drug-like small molecules targeting this important translation initiation factor.(9) A major advance came from eFFECTOR Therapeutics in a patent application disclosing a series of 4-oxo-3,4-dihydropyrido[3,4-D]pyrimidines with nanomolar binding affinity for eIF4E and evidence of cellular and *in vivo* efficacy.(32) We previously synthesized an analogue from this patent, eFT-565 (**1B** in Figure 1B), and characterized the compound’s cellular on-target eIF4E inhibitory activity using a live-cell RNA-protein interaction assay.(61) Our analysis confirmed the nanomolar potency of this compound with a measured IC_50_ value of 73 nM in engineered HEK293 cells(61) in-line with its reported and our measured *in vitro* inhibitory activities determined using a fluorescence polarization (FP) assay (Figure S1A). Orthogonal confirmation of target engagement was determined using the cellular thermal shift assay (CETSA) which demonstrated binding and stabilization of eIF4E greater than m^7^GMP which was used as a positive control (Figure S1B). As further characterization, we analyzed anti-proliferative activity against a panel of cancer cell lines previously shown to be sensitive to eIF4E inhibitors.(29, 32, 41) Anti-proliferative activity, as determined using the CellTiter-Glo^®^ luminescent cell viability assay, was observed across all cell lines tested with measured IC_50_ values of 5−15 μM (Figure S1C). Importantly, minimal toxicity has been observed with eFT-565 in non-cancerous cell lines including HEK293 and rat primary hippocampal neurons.(61, 62)

Previous studies have established the high eIF4E dependency of BRAF^V600E^ mutant cancer cell lines.(39, 40) Indeed, in work from our group, we demonstrated the on-target anti-proliferative activity of **1A** in the BRAF^V600E^ melanoma cell line A2058 (Figure S1D).(41) **1B** was similarly found to exhibit anti-proliferative activity in this cell line with a measured IC_50_ value of 15 μM after a 48-h treatment (Figure S1C and Table S1). To provide evidence of the on-target activity of **1B** in this cell line, we performed a cap competition assay using immobilized m^7^GDP resin which showed displacement of the cap at concentrations >2.5 μM (Figure 2A).(63) We further examined the impact of **1B** on the expression of oncoproteins known to be translated by eIF4E, ornithine decarboxylase 1 (ODC1), cyclin D1 (CCND1), and cyclin D3 (CCND3).(9) After treatment of A2058 cells for 6 h with 15 μM **1B**, significant decreases were observed in the protein levels of each cap-dependent oncoprotein in comparison to actin which was used as an eIF4E-independent loading control in Western blot analysis (Figure 2B). To determine the translation inhibitory activity of **1B**, we used the surface sensing of translation (SUnSET) assay and found that **1B** dose-dependently inhibited protein synthesis after a 6-h treatment (Figure 2C).(64) Combined with our prior target engagement studies, these findings provided confidence for using **1B** as a chemical probe for studying eIF4E-dependent translational control.

**Figure 2:**
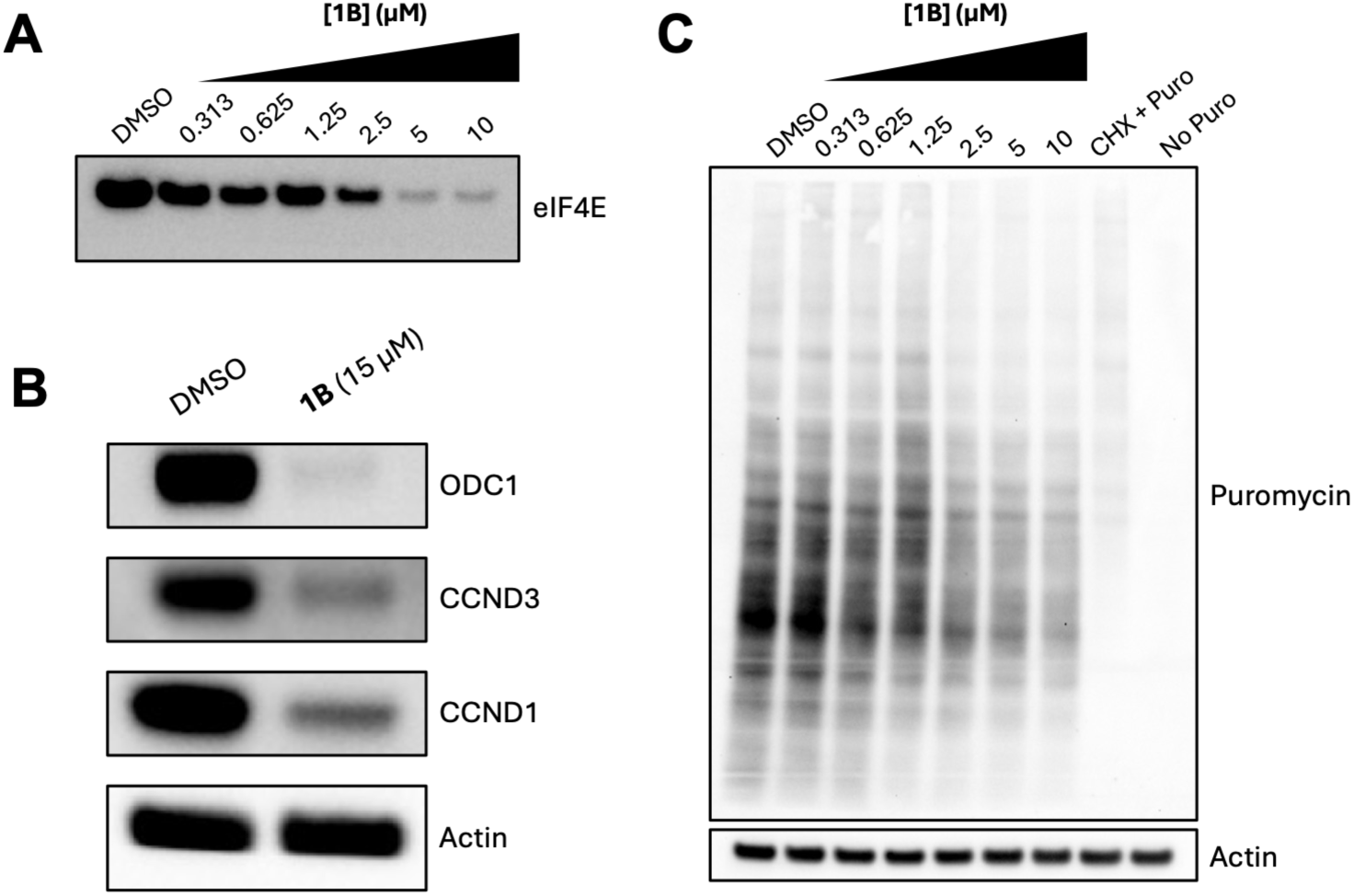
Characterization of the cap-competitive eIF4E inhibitor eFT-565 (**1B**) in A2058 cells. (**A**) Target engagement as measured using an m^7^GDP cap competition assay. (**B**) Inhibition of translation as measured using the SUnSET assay. CHX = cycloheximide. Puro = puromycin. (**C**) Protein levels of eIF4E-dependent transcripts following treatment with **1B**.

### Ribosome sequencing of the BRAF-mutant melanoma translatome with eIF4E inhibitors

Because eIF4E-sensitive transcripts may depend upon several different mechanisms of eIF4E regulation,(16, 20–27) we hypothesized that mechanistically distinct, eIF4E-targeted inhibitors could be used as chemical probes to study differential regulation of cap-dependent transcripts in cancer. To enable our comparative analysis, we used ribosome sequencing (Ribo-seq)(63) to generate a snapshot of the active translatome in A2058 cells treated with **1A**, **1B**, or **1C** (Figure 1B). Ribo-seq uses deep sequencing of mRNA fragments that are protected by ribosomes (RPFs) during RNase treatment to determine the density and exact position of ribosomes along mRNA molecules, allowing the measurement of the translation efficiency of mRNAs across the transcriptome.(65) Cells were treated with **1A** or **1B** at their IC_50_ doses determined by 48-h viability assays to ensure robust biological activity (40 μM and 15 μM, respectively; Figure S1D). A 6-hour treatment time was chosen, as we observed a reduction in translation at this timepoint without affecting cell viability (Figures 2C and S2). Cells were also treated for 6 h with 1 µM **1C**, the dose at which complete inhibition of eIF4E phosphorylation was observed (Figure S2).

Differential translation efficiency analysis determined by integration of RNA-seq and Ribo-seq data identified 305 annotated genes with decreased translation efficiency (TE) in cells treated with **1A** and 1,470 annotated genes with decreased TE in cells treated with **1B** in-line with their differential potencies (Figures 3A−3B and Figure S1D). For all treatment conditions, significant genes with decreased TE were defined as having a log fold change less than -1 and false discovery rate (FDR) < 0.05. In the **1A** treatment condition, we observed that many of the top hits were classified as immediate early genes (IEGs) which are rapidly transcribed under conditions of cell stress independent of protein synthesis.(65–70) Indeed, bulk RNA-seq data showed a significant increase in the transcription of many IEGs, while ribosome-protected fragment (RPF) count data showed no change in ribosome occupancy of the transcripts (Table S2). We therefore interpreted the decreased TE of these IEGs as an artefact of their robust increase in transcription in response to cell stress and elected to exclude them from further analysis, lowering the number of genes with decreased TE following **1A** treatment to 280 transcripts. Treatment with **1C** affected the translatome to a much lesser extent than the cap-competitive inhibitors; only 69 annotated transcripts had decreased TE, and 133 annotated transcripts had increased TE after 6 h (Figure 4A and Table S1).

**Figure 3:**
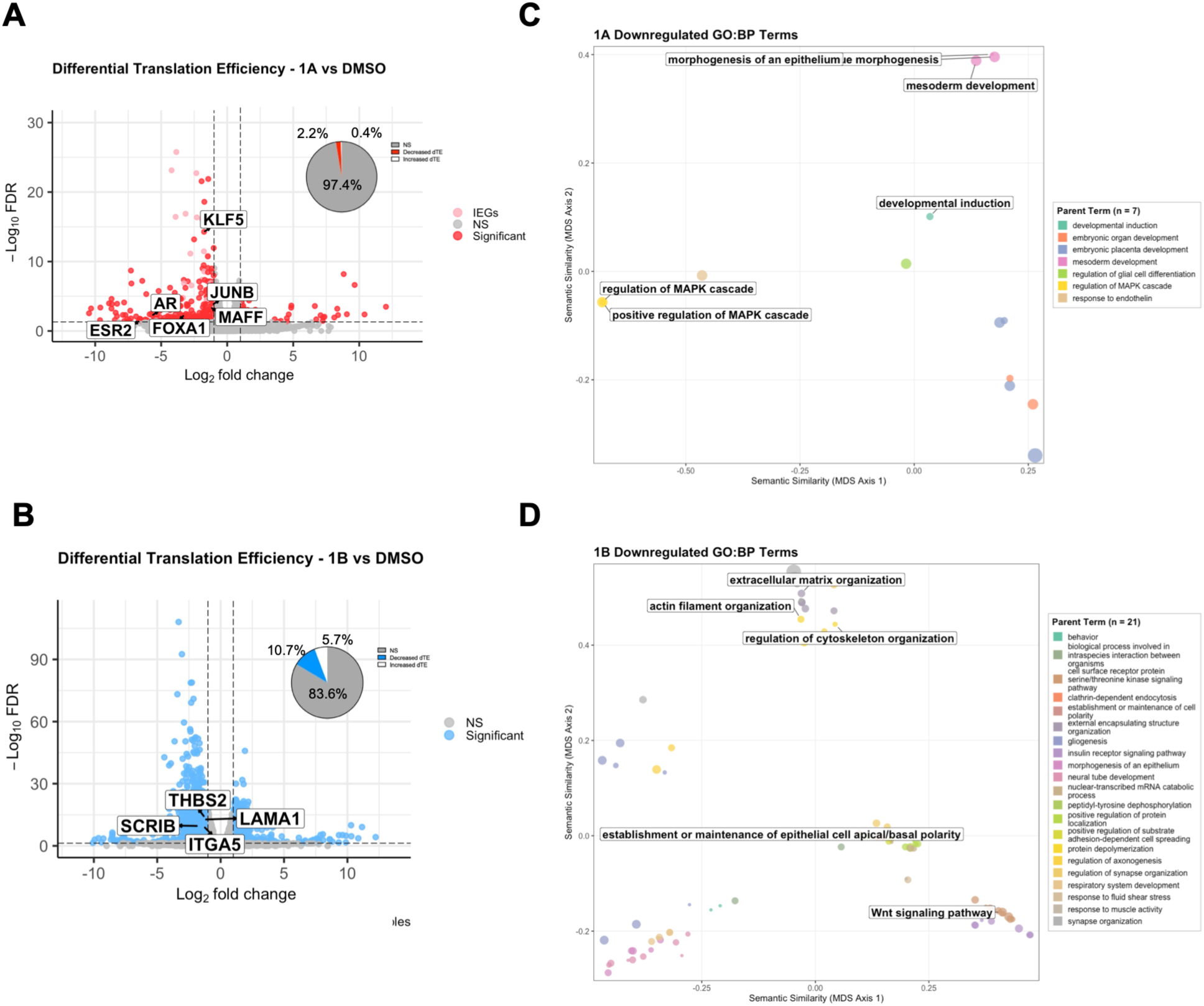
Ribosome sequencing in A2058 cells treated with cap-competitive eIF4E inhibitors. (**A**), (**B**) Volcano plots of differentially translated genes following **1A** or **1B** treatment, respectively. Significant genes are defined as those with log fold change > 1 or < -1 and FDR < 0.05. (**C**), (**D**) Gene ontology plots summarizing the associated biological processes of genes with decreased TE following **1A** or **1B** treatment. Terms are clustered by semantic similarity.

**Figure 4:**
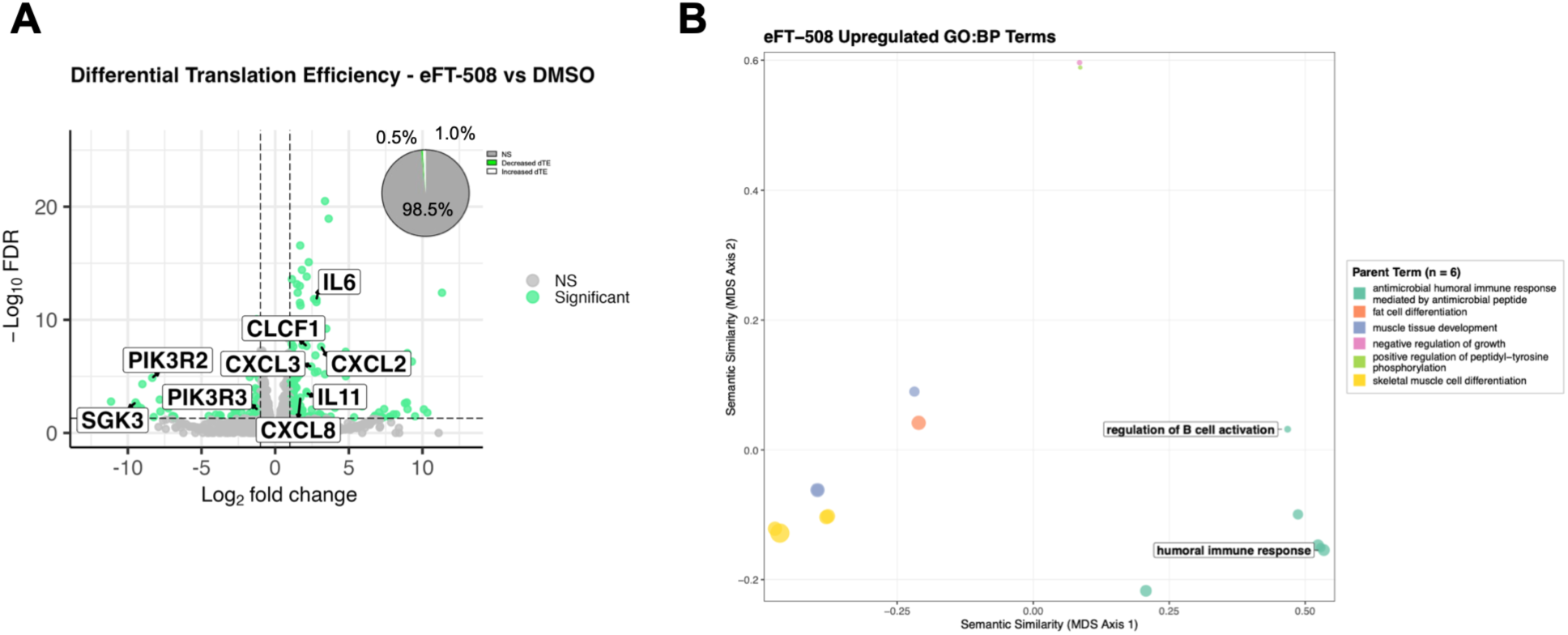
Ribosome sequencing in A2058 cells treated with MNK1/2 inhibitor **1C**. (**A**) Volcano plot of differentially translated genes following treatment. Significant genes are defined as those with log fold change > 1 or < -1 and FDR < 0.05. (**B**) Gene ontology plot summarizing the associated biological processes of genes with increased TE following treatment. Terms are clustered by semantic similarity.

Despite sharing the same mechanism of action, **1A** and **1B** decreased the TE of very different groups of genes with only 96 genes in common between the two treatments (Figure S3 and Table S3). As **1A** is less potent than **1B** and is not immediately in its bioactive form when taken up into cells as it is a prodrug,(41) it is possible that the pool of differentially translated genes identified in the **1A** treatment represents those that are most immediately impacted by eIF4E inhibition. Bioinformatic analysis revealed that genes modulated following **1A** treatment were involved in biological processes including embryonic development and differentiation, as well as regulation of the MAPK signaling cascade, one of the major upstream regulators of eIF4E (Figures 1A and 3C and Table S4). Within the categories of differentiation and development-associated transcripts were transcription factors (TFs) involved in oncogenic transformation, cancer stem cell maintenance, and metastasis, including members of the zinc-finger protein family like Krüppel-like factor 5 (*KLF5*); hormone-dependent TFs including androgen receptor (*AR*), forkhead box A1 (*FOXA1*), and estrogen receptor 2 (*ESR2*); and members of the AP-1 complex including Jun proto-oncogene B (*JUNB*) and MAF BZIP transcription factor F (*MAFF*).(71–74) Notably, while *MAFF* and *JUNB* are classified as IEGs, their decrease in TE was not accompanied by an increase in transcription (Table S2). Given that cap analogue prodrug **1A** lowers the translation efficiency of these key oncogenic TFs, it is plausible that targeting eIF4E by this mechanism would hinder processes that promote cell plasticity and metastasis.

Like **1A**, **1B** affected the TE of genes involved in cell differentiation and development. In contrast to **1A**, it also reduced the TE of genes involved in Wnt signaling, regulation of cell polarity, extracellular matrix (ECM) formation, and cytoskeletal and actin filament organization (Figure 3D and Table S4). As cells were treated for only 6 h, these genes are likely downstream effectors of direct eIF4E inhibition and provide glimpses into the broader phenotypic consequences of modulating translation initiation. Importantly, identification of cellular adhesion and structure-related processes as eIF4E-dependent processes is consistent with a previous 50% knockdown study of eIF4E in mouse embryonic fibroblasts.(16) Further, the recently published study characterizing eIF4E inhibitor PF-07293623 in prostate cancer cells found that eIF4E inhibiton led to a loss in the production of proteins involved in cytoskeletal formation and organization, supramolecular fiber organization, and other processes associated with cellular structural integrity.(20) These similar findings in two different cell types are encouraging and, combined with our results, strongly suggest that a major functional consequence of reducing levels of cap-bound eIF4E in cells is the decreased production of proteins involved in maintaining cellular structure integrity.

As an indirect inhibitor of eIF4E, the MNK1/2 inhibitor **1C** affected the TE of fewer genes than the cap-competitive inhibitors (Figure 4A). Genes with decreased TE included *PIK3R2* and *PIK3R3*, components of the phosphoinositide 3 kinase, which is a major oncogenic driver and upstream regulator of eIF4E (Table S1).(1) *SGK3*, a downstream effector of the PI3K-AKT-independent signaling pathway, also had decreased TE.(75) These results align with previous findings that MNK1/2 is intimately connected to the PI3K/mTOR signaling pathway.(76–79) We also observed an unexpected increase in the TE of pro-inflammatory cytokines and chemokines, *IL-6*, *IL-11*, *CLCF1*, *CXCL2*, *CXCL3*, and *CXCL8* (Figure 4A). This induction is likely transient as a cellular defense mechanism as **1C** has been shown to resensitize solid tumors to immunotherapies through downregulation of cytokines, chemokines, and PD-L1 protein likely through modulating the surrounding tumor microenvironment in *in vivo* models with intact immune systems. (27, 37, 38, 76, 80–82) We hypothesize that these effects cannot be recapitulated in a cultured cell line necessitating *in vivo* analyses to fully decipher the translational consequences of MNK1/2 inhibition.

### eIF4E target transcripts contain long GC-rich 5’ UTRs

Previous studies have demonstrated that eIF4E-based regulation of mRNA translation is enhanced in target transcripts containing specific 5’ UTR sequences motifs.(16, 21, 83) We therefore analyzed the 5’ UTRs of transcripts with decreased TE to determine if enriched sequence-specific motifs could be identified using these inhibitors with differential eIF4E inhibitory activity. Due to the low number of transcripts affected by **1C**, only eIF4E inhibitors **1A** and **1B** were included in this analysis. To paint an accurate picture of the 5’ UTRs in the A2058 cell line, 5’ UTRs from bulk RNA-seq fastq files were quantified and filtered for the most abundant isoform for each transcript. The most abundant 5’ UTR isoforms were then used to perform motif enrichment analysis using the MEME-Suite software toolkit.

Strikingly, **1B** target transcripts contained a distinct GGC-repeat motif near the 5’ end that is associated with eIF4A sensitivity and is predicted to fold into highly ordered secondary structures (Figure 5A).(84, 85) This motif was identified in 17.2% of genes with decreased TE in the **1B** treatment condition (Table S5). We reasoned that a potent cap analogue like **1B** has the potential to disrupt the entire eIF4F complex including the unwinding of 5’ UTRs by eIF4A, and indeed, we saw evidence of eIF4A dissociation from eIF4F in A2058 cell lysate (Figure S4). We also observed that this highly structured motif tended to reside near to the cap (Table S5), which is known to be prohibitive for translation due to hindrance of 43S preinitiation complex recruitment.(86) Consequently, mRNAs containing this cap-proximal motif are likely sensitive to treatment with a potent eIF4E inhibitor. Additionally, 14.5% of **1B** target 5’ UTRs contained a cytosine-rich motif that closely resembles the published CERT motif (Figure 5A and Table S6), which was shown to confer sensitivity to translation of mRNAs by eIF4E.(16) Similar to previous studies that revealed the eIF4E sensitivity of transcripts containing the CERT motif, (16) we found that 5’ UTRs containing this cytosine-rich motif often had multiple copies (Table S6), driving their high GC content. We then compared the 5’ UTR lengths, GC content, and minimum free energies of the **1B** target transcripts with non-target transcripts. 5’ UTRs of **1B** target transcripts had much higher GC content than nontarget UTRs, which correlated with lower minimum free energy (Figures 5B and S5). These findings are in-line with the GGC-repeat and CERT-like motifs and suggest that **1B** target 5’ UTRs contain complex secondary structures. A long 5’ UTR with high GC content and low minimum free energy is characteristic of known oncogenic eIF4E-associated mRNAs.(87)

**Figure 5:**
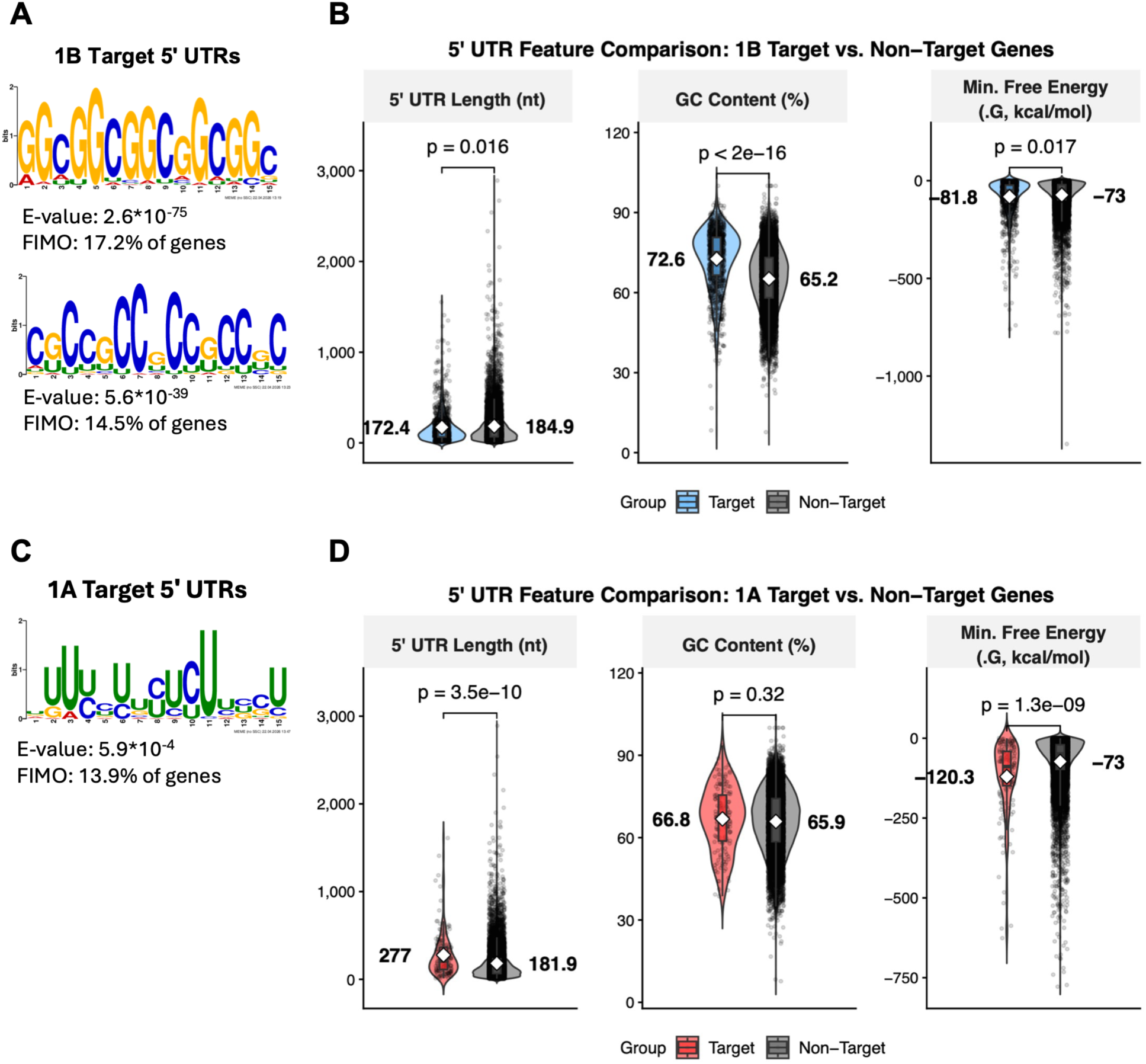
eIF4E target transcripts contain long GC-rich 5’ UTRs. (**A**) GGC-repeat and CERT-like motifs enriched among the 5’ UTRs of differentially translated mRNAs for **1B**. (**B**) Violin plots comparing features of **1B** target (n = 1,214) and nontarget (n = 9,592) 5’ UTRs. (**C**) Pyrimidine-rich motifs enriched among the 5’ UTRs of differentially translated mRNAs for **1A**. (**D**) Violin plots comparing features of **1A** target (n = 155) and nontarget (n = 10,492) 5’ UTRs.

**1A** target transcripts, on the other hand, were slightly enriched for a pyrimidine-rich motif found in 13.9% of genes with decreased TE (Figure 5C and Table S7). This motif bears resemblance to the Pyrimidine-Rich Translational Element (PRTE) found in the 5’ UTRs of mTOR-sensitive mRNAs.(21) In line with this, we found that treatment with **1A** increases 4E-BP1 binding to eIF4E, indicative of mTOR inhibition (Figure S6). It is possible that **1A** causes indirect inhibition of mTOR through induction of cell stress. When we compared the 5’ UTR features of **1A** target transcripts and non-target transcripts, we found that **1A** target 5’ UTRs were significantly longer and had lower minimum free energies than nontarget 5’ UTRs, suggesting more stable RNA structures as previously found for cap-dependent transcripts (Figure 5D).(19) Unlike the **1B** target 5’ UTRs, the GC content of **1A** target transcripts did not differ significantly from nontarget transcripts.

To determine the functional relevance of the GGC-repeat and cytosine-rich motifs on eIF4E-driven cap-dependent translation, we generated representative 5’ UTR luciferase reporter constructs containing the canonical motifs alongside a control pGL3 vector with a very short, unstructured 5’ UTR. The 5’ UTR of *TTBK2* was selected as a model for the GGC-repeat transcripts and *OBSL1* was selected as a model for the cytosine-rich motif. Constructs were transfected into A2058 cells to assess efficiency of Firefly luciferase translation with and without **1B** treatment. Firefly luciferase (Fluc) expression was measured using the Dual-Luciferase Reporter Assay System and normalized to Firefly luciferase RNA measured by RT-qPCR. We found that, regardless of the 5’ UTR length and sequence, **1B** strongly inhibited expression of Fluc (Figure S7). While we anticipated differential sensitivity to translation with the different motifs, this result was not surprising given that **1B** is a highly potent inhibitor of eIF4E and significantly inhibits translation (Figures 2C and 3B). We also observed a decrease in Firefly mRNA levels, which is likely due to cellular stress induced by translation inhibition (Figure S7). Interestingly, the different 5’ UTRs caused different baseline expression levels of Fluc. The *TTBK2* 5’ UTR with a GGC-repeat motif near the 5’ end was associated with lower Fluc expression overall (Figure S7), likely because of its highly structured nature.(86) In contrast, the pGL3 control plasmid with a short and unstructured 5’ UTR had high baseline Fluc expression (Figure S7). This is in line with the well-established finding that mRNA secondary structures are important regulators of translation.(16, 21, 83, 86)

### 1B inhibits the migration of A2058 cells by modulating the extracellular matrix

Dysregulation of a cell’s physical structure, both internally through its cytoskeleton and externally through the ECM, can hamper its mechanical stability and mobility.(88–90) Wnt signaling, particularly the noncanonical pathways, are activated during melanoma progression and promote cell migration by regulating actin cytoskeleton structures, polarization, and motility.(91) Thus, we hypothesized that a major phenotypic consequence of treatment with **1B** was a reduction in cell migratory capacity. A2058 is a cell line with high metastatic potential, making it an excellent model in which to study the migration phenotype.(92) A wound healing assay was performed to visualize changes in the collective migration of A2058 cells following treatment with **1B** over 36 h. To minimize cell death during this prolonged treatment period, the lowest dose at which eIF4E is fully occupied by **1B** in cells was used (Figure 2A).(61) Excitingly, **1B** caused significant inhibition of wound closure relative to DMSO, with > 50% of the wound area remaining after 36 h (Figures 6A−6B). Cells treated with **1A**, which does not modulate the TE of migration-associated genes, migrated at a similar rate to cells treated with DMSO.

**Figure 6:**
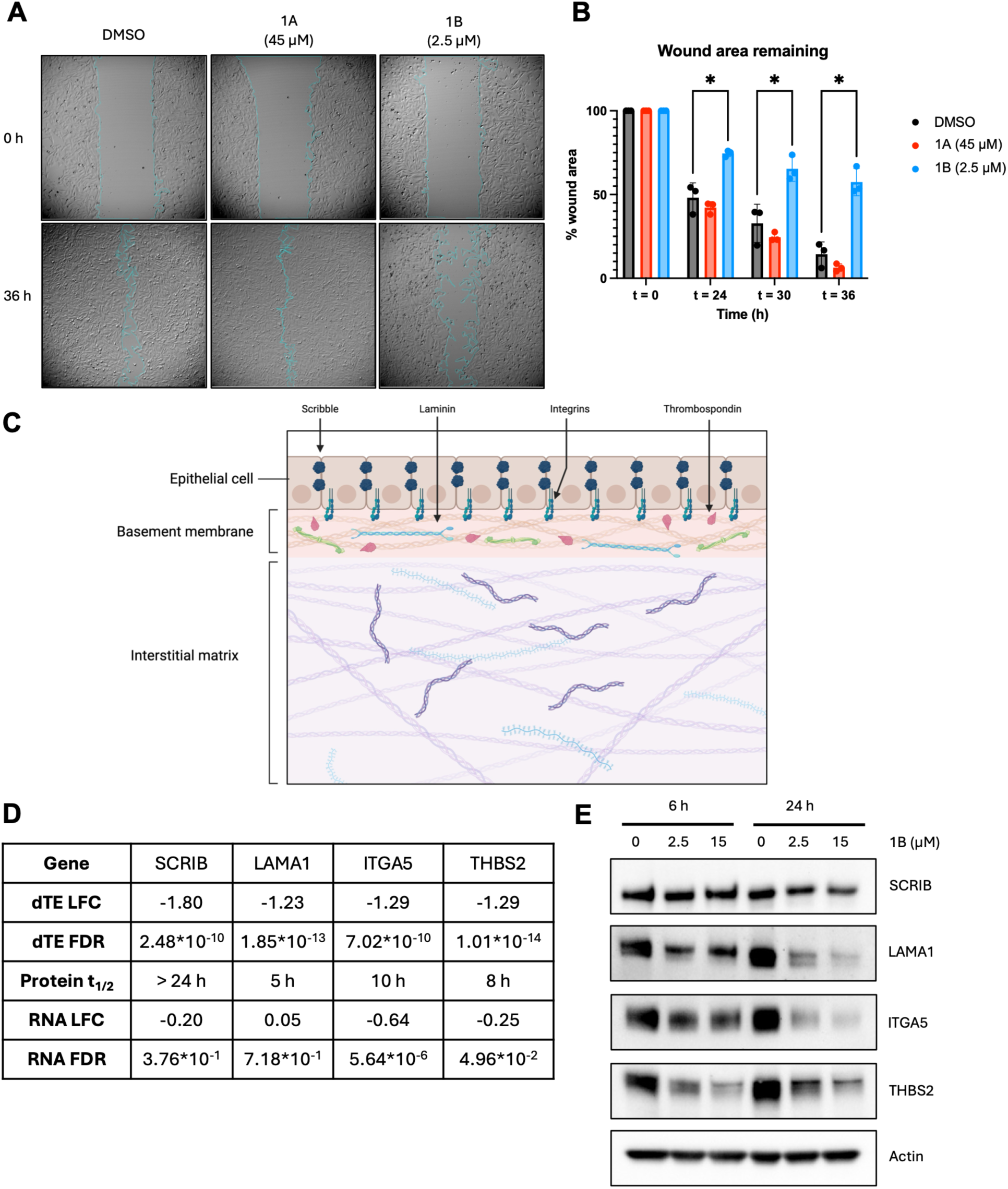
**1B** inhibits migration of A2058 cells by modulating the extracellular matrix. (**A**) Differential interference contrast (DIC) images of cell migration after treatment with DMSO, **1A**, or **1B** after 36 h. (**B**) Percentage of wound area remaining after 24, 30, and 36 h. (**C**) **1B**-sensitive genes in the ECM. (**D**) Log fold changes and FDR values of differential translation efficiency and RNA expression, and an estimated protein half-life for each gene. Protein half-life was estimated using data from the Harvard short-lived proteins database. (**E**) Western blot showing protein expression levels of representative genes after 6 and 24 h of treatment with **1B**.

The ECM acts as a physical scaffold for cells and tissues to enable adherence, motility, and communication with other cells. During tumor development, it becomes stiffer through excess synthesis of ECM components, which activates a multitude of signaling pathways that promote pro-migratory phenotypes.(89, 90) Numerous basement membrane ECM proteins and cell surface proteins that interact with the ECM were demonstrated to have decreased TE following treatment of A2058 cells with **1B** (Figures 56−6D and Table S1). We therefore selected representative transcripts of the ECM and transcripts of associated signaling proteins from our Ribo-seq analysis for additional validation. Importantly, the selected proteins have short half-lives, making changes in their expression levels easily detectable by Western blot.(60) Supporting a model for translational control of ECM proteins, we observed dose- and time-dependent decreases in the levels of Laminin alpha-1 (LAMA1), Integrin alpha-5 (ITGA5), Thrombospondin 2 (THBS2), and Scribble (SCRIB) (Figure 5E). Differential expression analysis of bulk RNA demonstrated that there were no significant changes in expression of these genes at the transcription level (Figure 6D, Figure S8), providing additional evidence that the observed changes in protein expression occur at the level of translation. These findings demonstrate that **1B** causes the breakdown of the stiff ECM by preventing the translation of key structural and signaling proteins, thereby inhibiting cell migration.

## DISCUSSION

Cancer cells are dependent on enhanced protein synthesis to drive proliferation and survival in the face of various environmental stimuli. This process begins with initiation of cap-dependent translation, governed by the m^7^GpppX cap-binding protein eIF4E. eIF4E is tightly regulated in the cell, and its regulation status dictates the mRNA transcripts that are translated into functional proteins. eIF4E overexpression across many cancer types drives the production of oncoproteins involved in nearly every hallmark of cancer, and thus, eIF4E has been a highly sought-after therapeutic target. In this study, we used small-molecule inhibitors of varying potencies and mechanisms of action as chemical probes to elucidate the effects of differential eIF4E modulation on the translation of select pools of cap-dependent transcripts and subsequent phenotypic effects using the BRAF^V600E^ melanoma cell line A2058 as a disease model.

We found that cap-competitive inhibitors of eIF4E of different potencies affected the translation of unique pools of mRNA transcripts. The less potent prodrug, **1A**, reduced the translation efficiency of several oncogenic transcription factors and proteins involved in the MAPK signaling pathway, one of the upstream regulators of eIF4E. **1A** also elevated the transcription of immediate early genes (IEGs), likely as a stress response to inhibition of translation. Indeed, the induction of IEG expression in cells has been reported with other translation inhibitors like cycloheximide.(93) The more potent eFFECTOR analogue **1B** reduced the translation efficiency of over five times the number of transcripts as **1A** with increased transcription of a handful of IEGs. Unlike **1B**, **1A** is a prodrug and is not immediately bioactive in cells, thus, the dissimilarities in the profiles of differentially translated transcripts may represent distinct timepoints in the inhibition of cap-dependent translation initiation. **1A** provided a glimpse into the early cellular response to cap analogue treatment with the induction of the immediate early gene response and reduced translation of oncogenic transcription factors. **1B** provided insight into the downstream phenotypic consequences of direct eIF4E inhibition with reduced translation of genes involved in Wnt signaling, cell polarity, ECM formation, and cytoskeletal organization. Indeed, inhibition of these biological processes by **1B** culminated in reduced cell migration, highlighting a key hallmark of cancer that is impacted by direct eIF4E inhibition. Our findings, combined with those from two other studies that identified similar biological processes sensitive to eIF4E inhibition in different cancer types and oncogenic backgrounds (16, 20), point to the potential effectiveness of cap-competitive eIF4E inhibitors in cancers with high metastatic potential.

Unlike the cap-competitive inhibitors of eIF4E, inhibiting eIF4E phosphorylation via targeting MNK1/2 using **1C**, had a much weaker impact on the translatome. While a previous study which used a UV crosslinking approach for investigating eIF4E phosphorylation-dependent binding to capped mRNAs revealed a greater set of **1C**-dependent transcripts in HeLa cells, the authors did not measure downstream translational outputs.(24) As the biological activity of **1C** is most pronounced in immunological contexts, we hypothesize that *in vivo* analyses are necessary to fully investigate the translation inhibition effects of this drug. The safety and efficacy of **1C** was examined in several clinical trials; however, detailed analyses following these trials have yet to be reported.(94, 95) No clinical trials are ongoing currently.

The different potencies of **1A** and **1B** were further reflected by the sequence motifs enriched in the 5’ UTRs of genes with decreased translation efficiency. We found that **1B** disrupted the entire eIF4F complex and caused a decrease in overall translation. Consequently, we saw strong enrichment of an eIF4A-sensitive GGC-repeat motif among target transcripts. This finding corroborates previous biochemical studies that demonstrated that in addition to initiating cap-dependent translation, eIF4E can also stimulate eIF4A helicase activity.(96) **1A** did not fully disrupt the eIF4F complex but increased 4E-BP1 binding to eIF4E. In line with this, we saw weak enrichment of a pyrimidine-rich motif resembling the mTOR-sensitive PRTE motif in the 5’ UTRs of **1A** target transcripts.(21) In addition, we saw enrichment of the established eIF4E-sensitive cytosine-rich motif (CERT) motif with **1B**.(16) Despite enrichment of specific motifs within the pool of transcripts with decreased TE following treatment with **1B**, data obtained using a luciferase reporter assay did not show increased sensitivity to these 5’ UTRs relative to a control plasmid. Instead, **1B** potently inhibited translation regardless of the 5’ UTR preceding the Firefly gene, consistent with its ability to more significantly inhibit overall translation in these cells. Our findings are in-line with another study which showed that **1B** inhibited global translation in HEK293 cells similar to cycloheximide after 24 h treatment.(62) Translation of capped reporter transcripts in both HEK293 cells and rat primary hippocampal neurons was also inhibited with **1B** treatment.(62) Interestingly, in these cells, translation inhibition was not accompanied by a decrease in cell viability as observed in A2058 cells.(62) While many cancer cells show a high dependency on eIF4E activity for survival, inhibition of eIF4E is not universally toxic. Indeed, while a 50% reduction in eIF4E was found to impede cellular transformation and significantly decrease tumor growth in a KRAS-driven lung cancer model, knockdown of eIF4E was compatible with normal development and global protein synthesis.^17^ Further evidence for the tolerability of eIF4E reduction in normal tissues stems from studies using eIF4E-targeted antisense oligonucleotides (ASO), which were similarly found to be non-toxic.^18^ Thus, we hypothesize that eIF4E-directed therapies may exhibit a suitable therapeutic index despite the widespread expression and activity of this translation initiation factor. Future work should aim to investigate the precise molecular features of eIF4E-sensitive cancers outside of BRAF^V600E^ and AR-null prostate cancers.(20, 39, 40)

Overall, we have demonstrated the utility of mechanistically distinct eIF4E inhibitors as chemical probes to elucidate the eIF4E-regulated translatome in cancer. We found that cap-competitive eIF4E inhibitors of different potencies modulate pools of transcripts that are distinct from other mechanisms of cap-dependent translation inhibition (e.g. MNK1/2 inhibition). Direct eIF4E inhibition reduces the translation of genes involved in several key oncogenic signaling pathways, resulting in reduced cell proliferation and migration. These findings pave the way for translational profiling and characterization studies in additional cell lines to enhance our understanding of the therapeutic potential of eIF4E inhibitors in cancer potentially paving the way for clinical investigation of these compounds as precision cancer therapeutics.

## ACKNOWLEDGEMENTS

The authors would like to thank Dr. Emilio Cárdenas for the synthesis of **1A**, Jesse Duque and Dr. Jason Rech for the synthesis of **1B**. Figures 1A and 6C and the graphical abstract were prepared using Biorender.

## AUTHOR CONTRIBUTIONS

Rachel L. O’Rourke (Conceptualization [equal], Formal analysis [equal], Investigation [lead], Methodology [lead], Project administration [equal], Validation [lead], Visualization [lead], Writing – original draft [lead]); Cristián F. Valls (Investigation [supporting]); Brandon J. C. Klein (Formal analysis [supporting], Investigation [supporting]); Marc E. Dean (Formal analysis [supporting], Investigation [supporting]); Anwesha Dagupta (Formal analysis [supporting]); Jim Clauwaert (Data curation [lead], Formal analysis [equal]); Amanda Falzetta (Methodology [supporting], Investigation [supporting]); Julianna Nichols (Investigation [supporting]); John R. Prensner (Project administration [supporting], Resources [supporting], Supervision [supporting], Writing – review & editing [supporting]); Amanda L. Garner (Conceptualization [equal], Funding acquisition [lead], Project administration [equal], Resources [lead], Supervision [lead], Writing – review & editing [lead]).

## SUPPLEMENTARY DATA

Supplementary Data are available at *NAR* Online.

---

**Figure S1:**
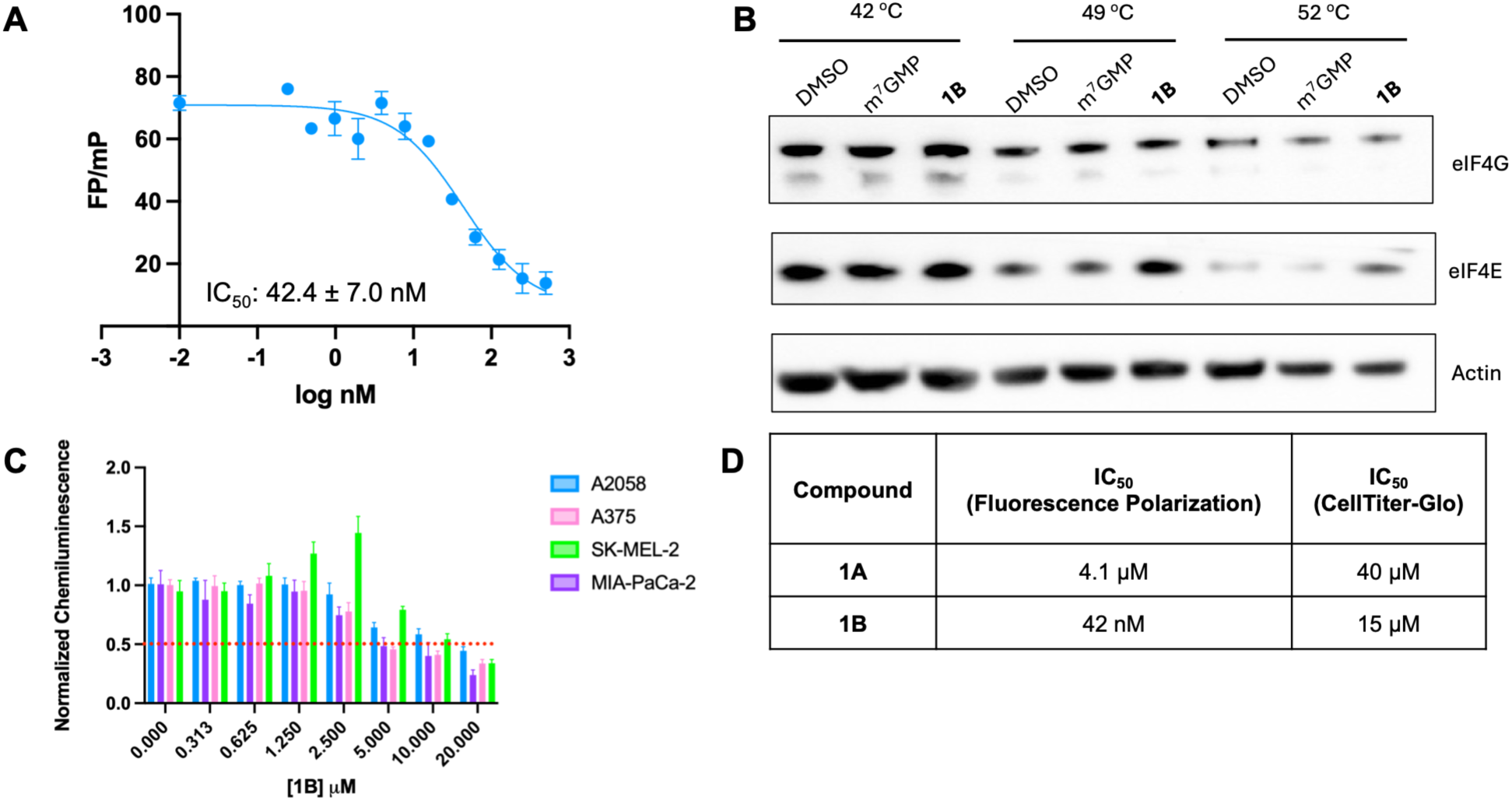
Characterization of eFT-565 **(1B**). (**A**) Biochemical inhibitory activity as measured using a fluorescence polarization assay. (**B**) Stabilization of eIF4E in HeLa cell lysate as determined via CETSA. Lysate was treated for 1 h with 10 μM of m^7^GMP or **1B**. Proteins were detected via Western blot. (**C**) Cell viability as measured using the CellTiter-Glo assay after 48 h treatment across eIF4E sensitive cancer cell lines. (**D**) Summary inhibitory activity of **1A** and **1B** CellTiter-Glo data are from A2058 cells.

**Figure S2:**
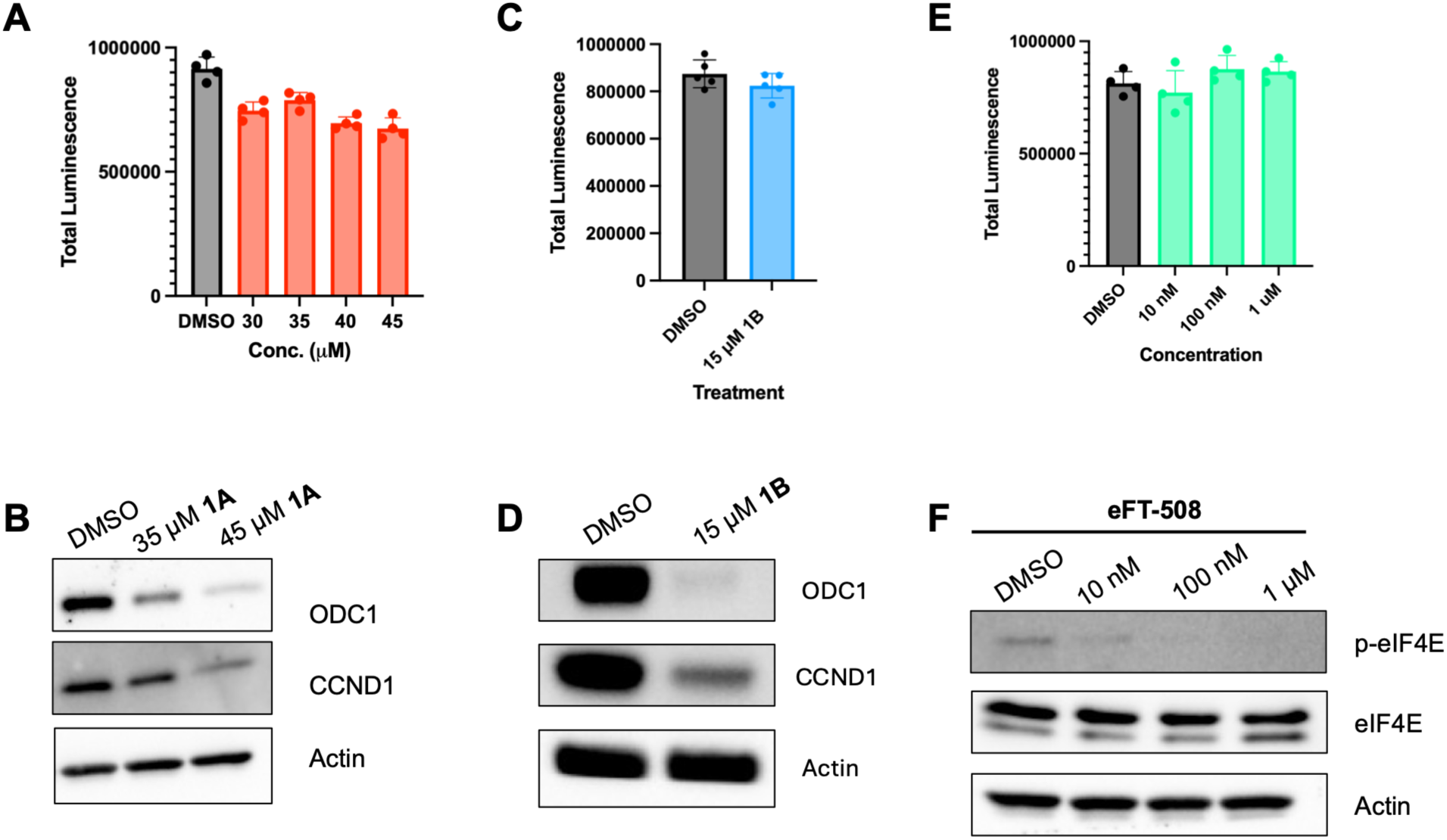
Inhibitor activity after 6 h treatment using in Ribo-seq studies. (**A**), (**C**), and (**E**) Cell viability as measured using the CellTiter-Glo assay after treatment with **1A**, **1B**, or **1C**, respectively. (**B**) and (**D**) Protein levels of select cap-dependent transcripts after treatment with **1A** or **1B**, respectively. Proteins were detected via Western blot. (**F**) Inhibition of eIF4E S209 phosphorylation after treatment with **1C**. Proteins were detected via Western blot.

**Figure S3:**
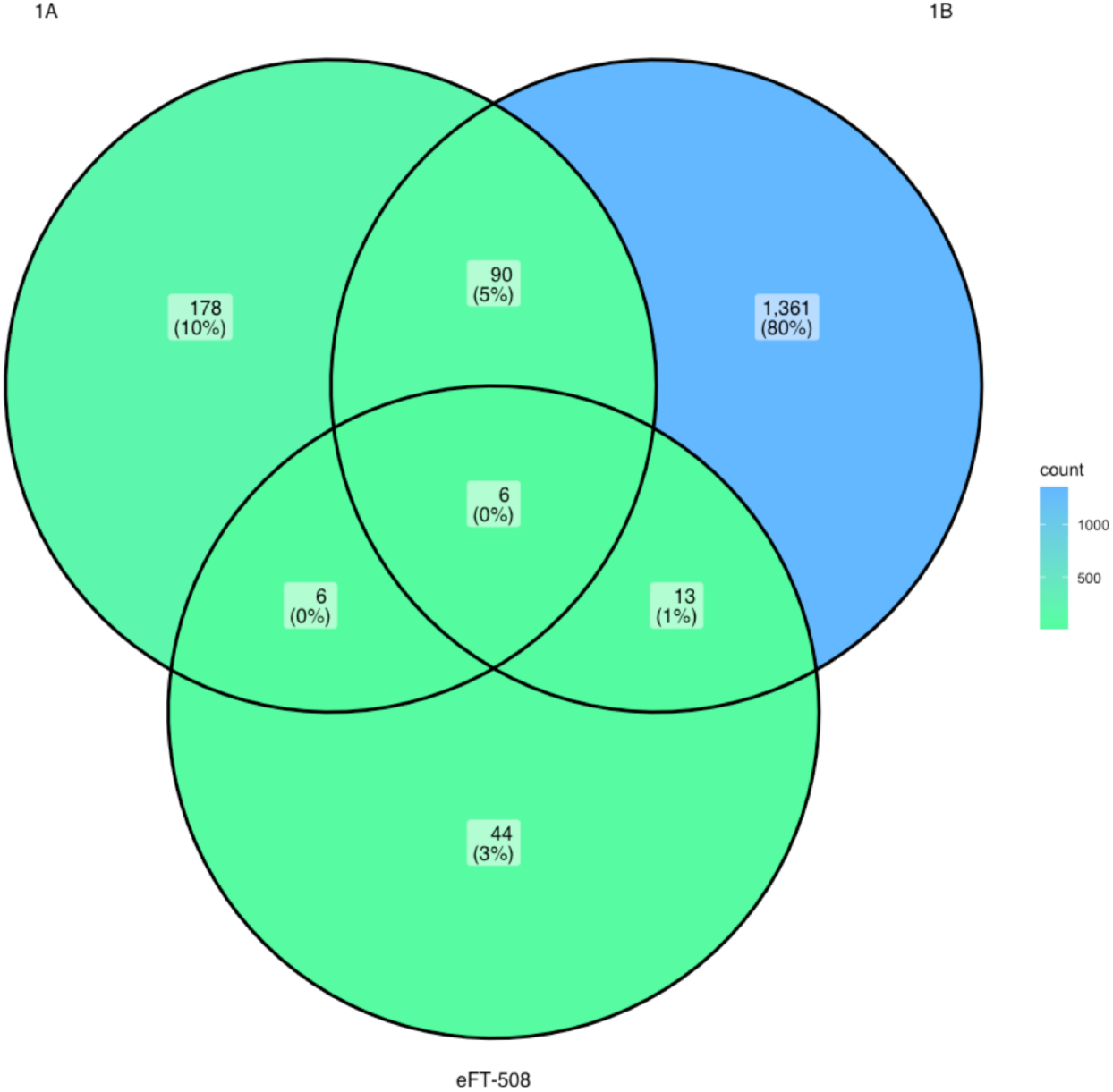
Venn diagram of overlapping genes with decreased TE following treatment with **1A**, **1B**, or **1C** (eFT-508).

**Figure S4:**
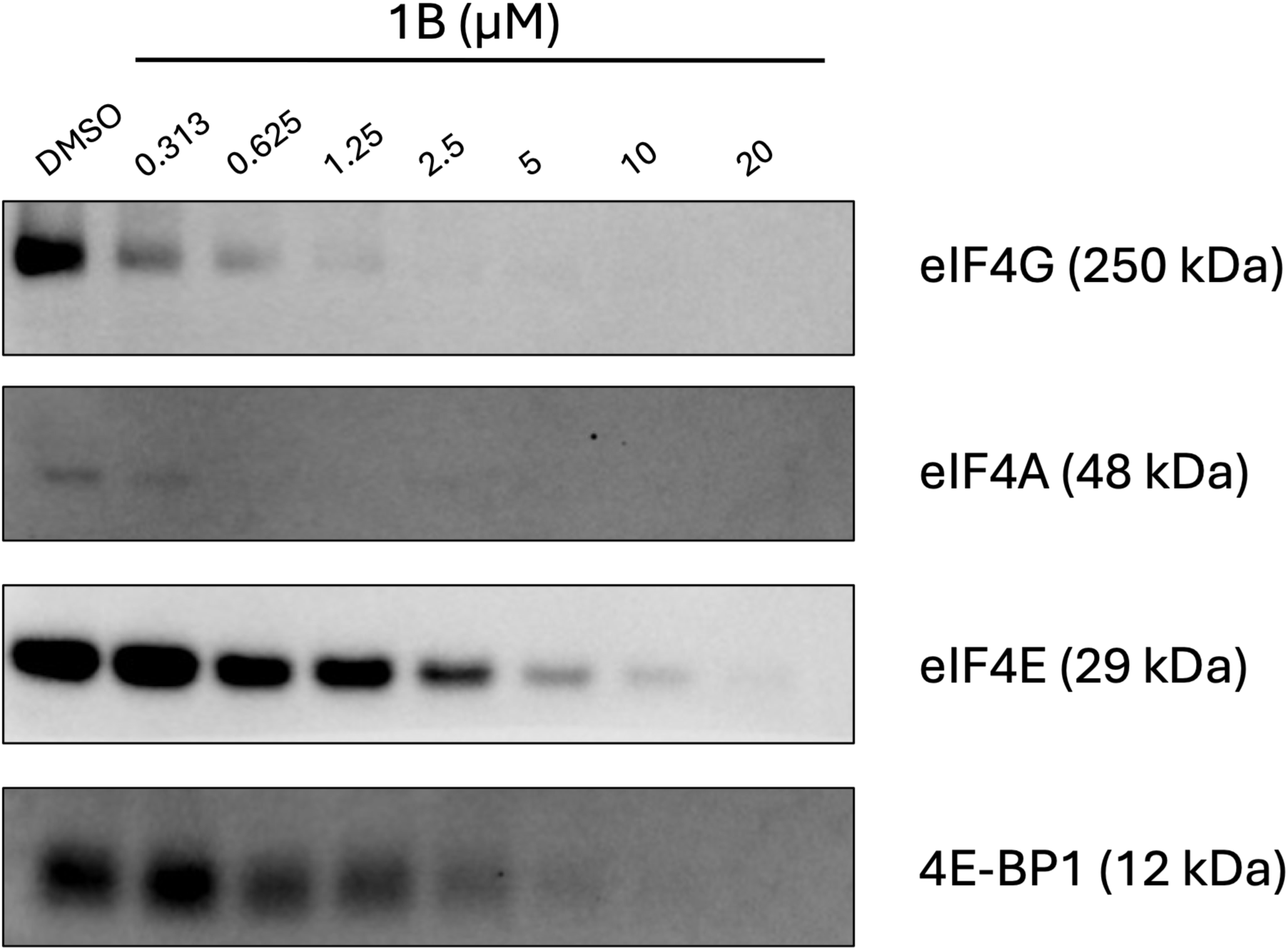
Measurement of eIF4F complex proteins after m^7^GDP affinity chromatography to enrich eIF4E and bound proteins after treatment with **1B** for 6 h in A2058 cells.

**Figure S5:**
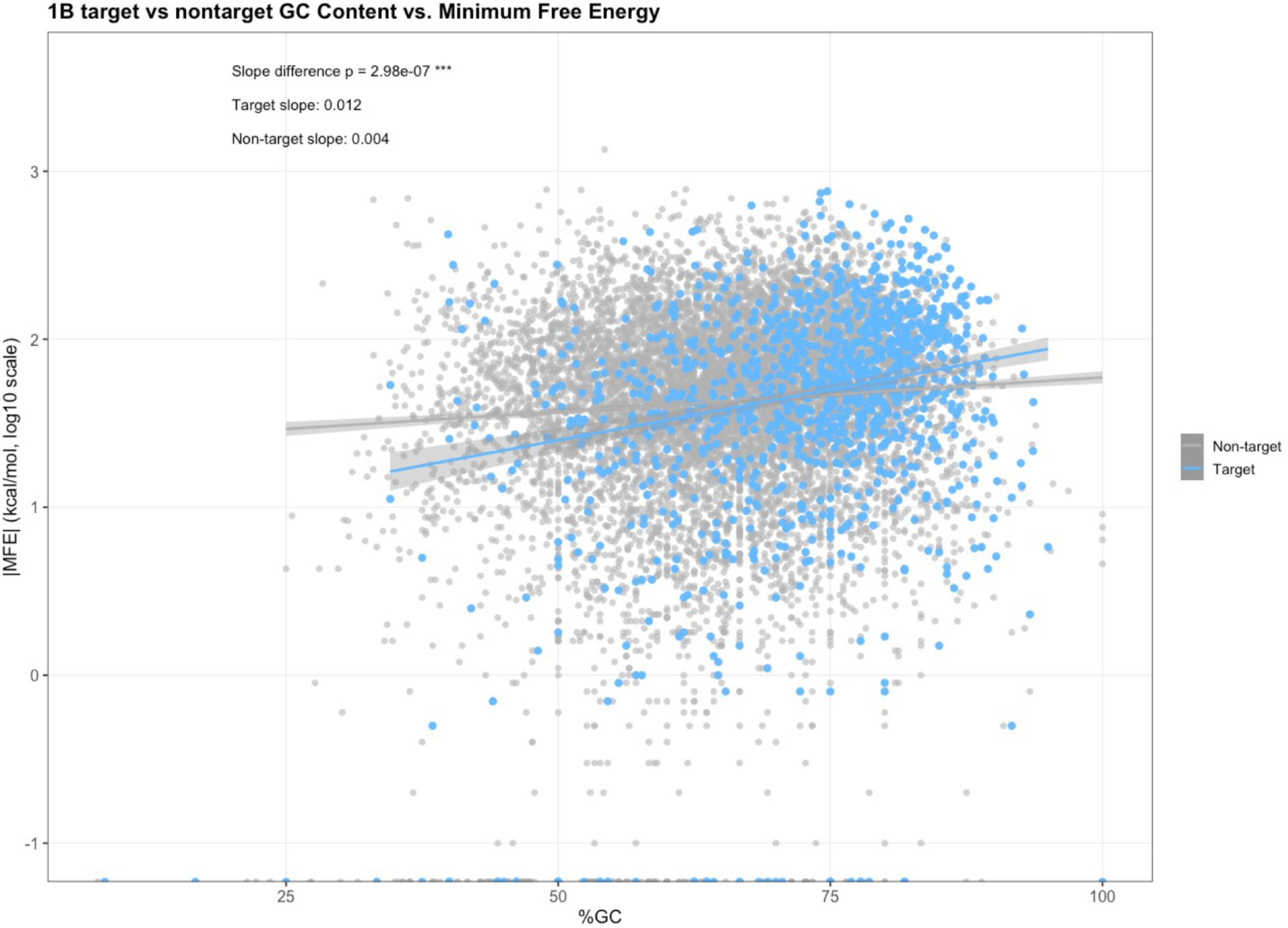
GC content vs. Minimum Free Energy (MFE) of **1B** target and non-target 5′ UTRs.

**Figure S6:**
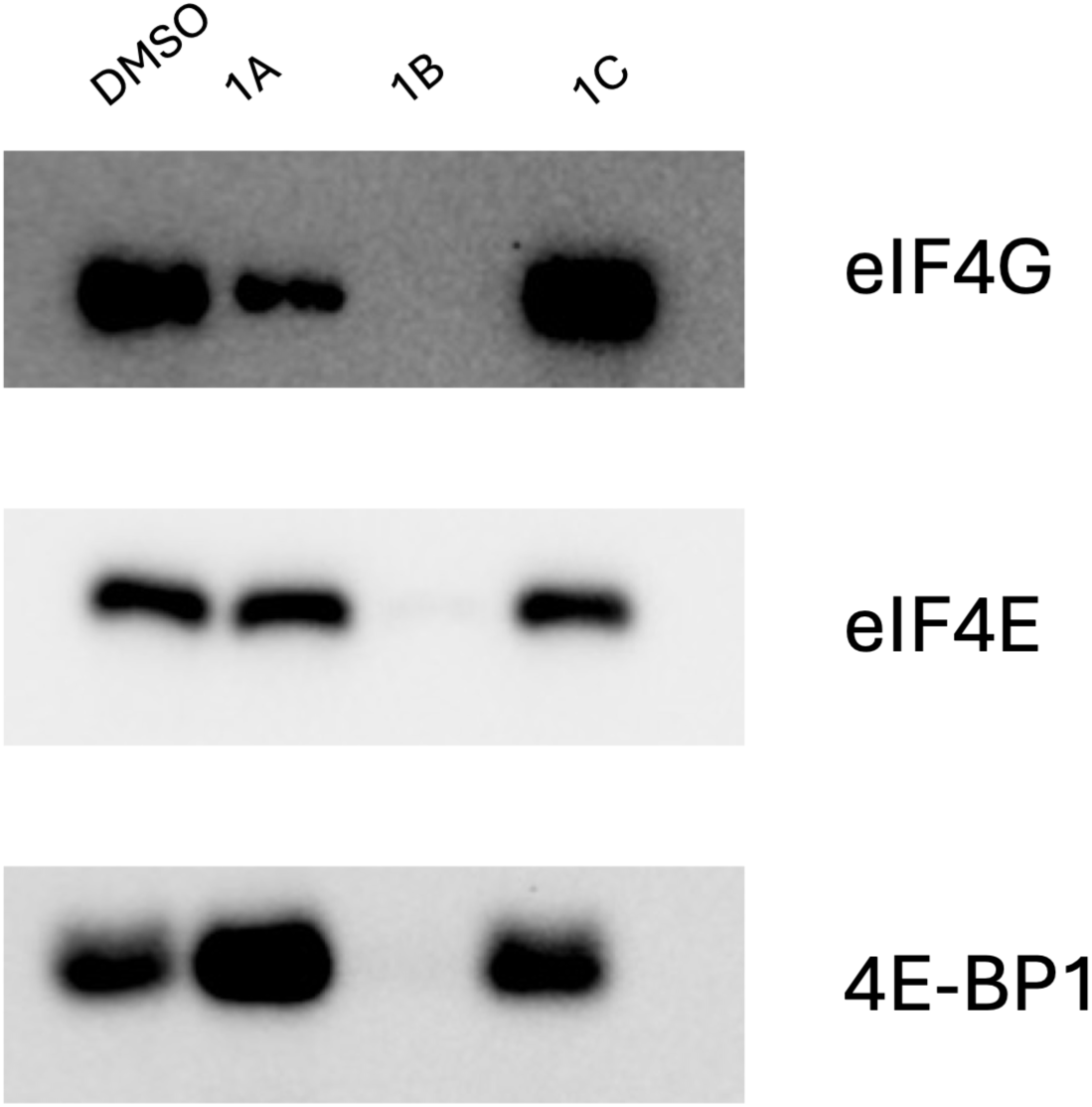
Measurement of eIF4F complex proteins after m^7^GDP affinity chromatography to enrich eIF4E and bound proteins after treatment with inhibitors for 6 h in A2058 cells.

**Figure S7:**
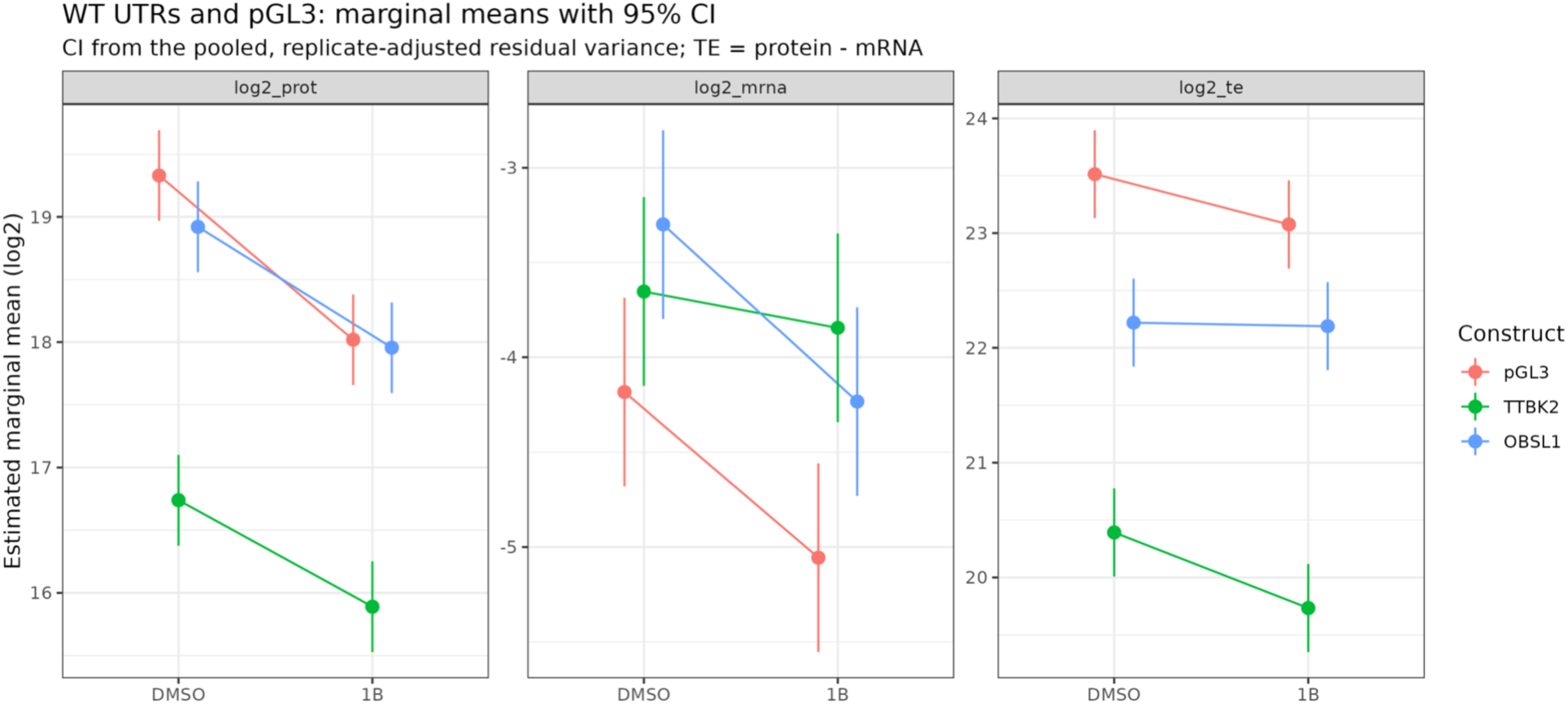
Translation efficiency of Firefly luciferase reporters with differing 5′ UTRs. Luciferase expression was normalized to Firefly luciferase mRNA levels. “prot” = luciferase luminescence signal; “te” = translation efficiency as determined by normalizing luciferase signal to mRNA levels measured by qPCR.

**Figure S8:**
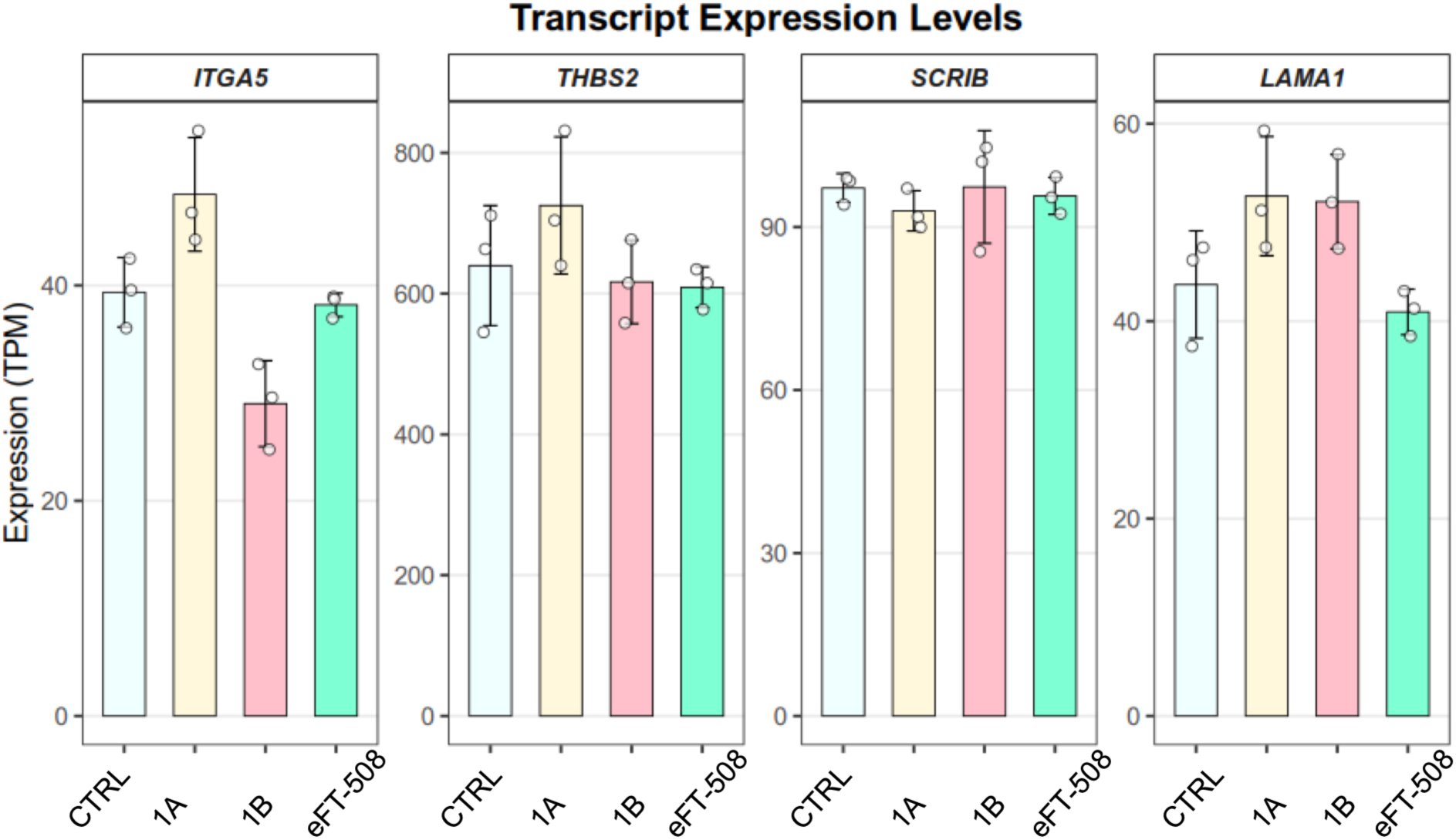
TPM counts of representative pro-migration transcripts.

