## Supplemental Figures for "Small-molecule translation initiation inhibitors as chemical probes to study the eIF4E-regulated translatome in BRAF^V600E^ melanoma cells"

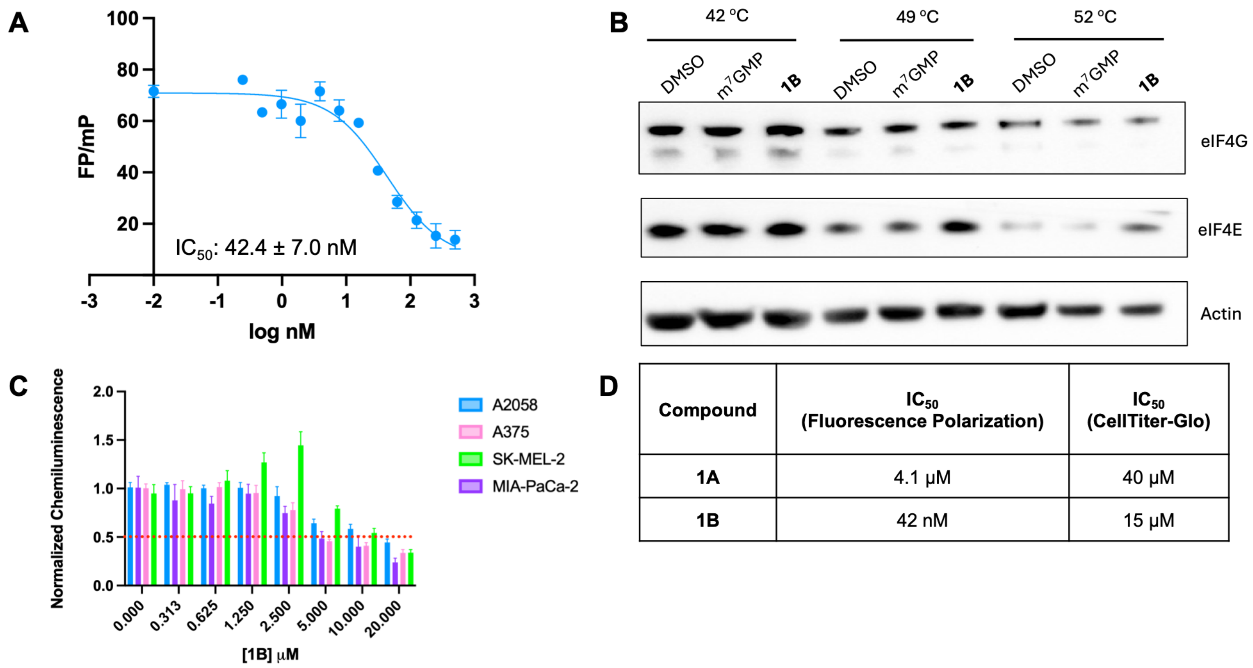


**D**

| Compound | $IC_{50}$ (Fluorescence Polarization) | $IC_{50}$ (CellTiter-Glo) |
| --- | --- | --- |
| **1A** | 4.1 μM | 40 μM |
| **1B** | 42 nM | 15 μM |

**Figure S1**: Characterization of eFT-565 **(1B**). (**A**) Biochemical inhibitory activity as measured using a fluorescence polarization assay. (**B**) Stabilization of eIF4E in HeLa cell lysate as determined via CETSA. Lysate was treated for 1 h with 10 μM of $m^7$GMP or **1B**. Proteins were detected via Western blot. (**C**) Cell viability as measured using the CellTiter-Glo assay after 48 h treatment across eIF4E sensitive cancer cell lines. (**D**) Summary inhibitory activity of **1A** and **1B** CellTiter-Glo data are from A2058 cells.

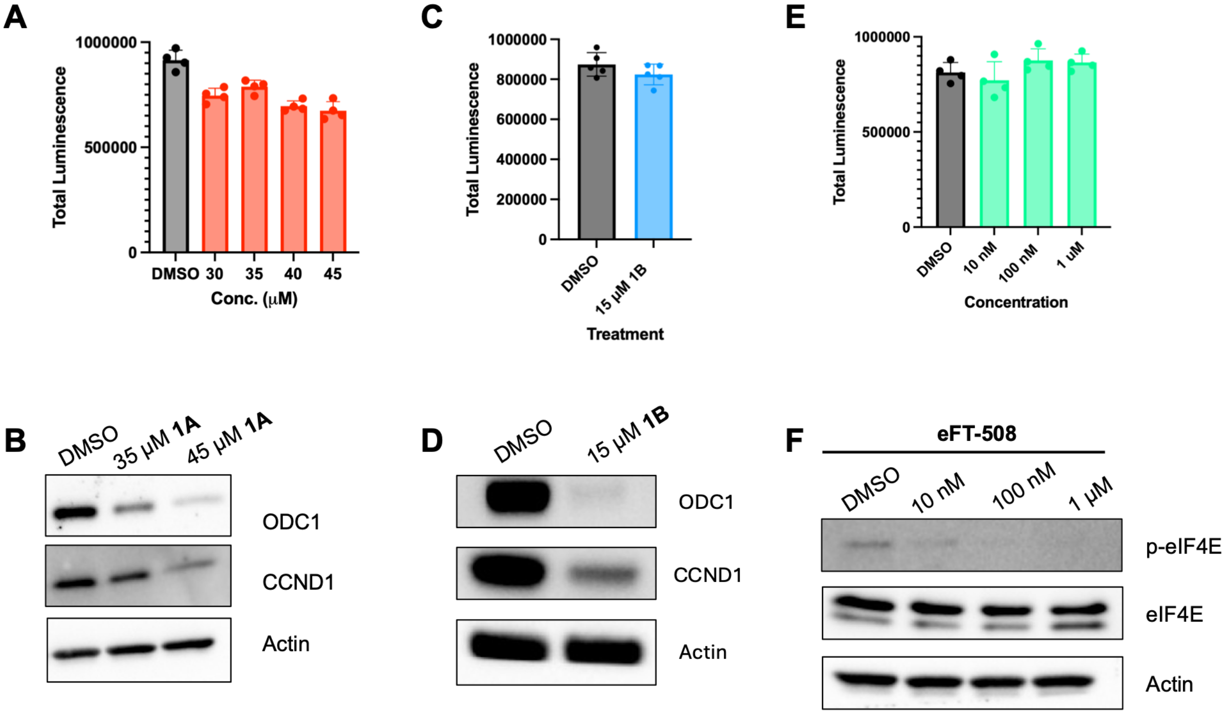


**Figure S2**: Inhibitor activity after 6 h treatment using in Ribo-seq studies. (**A**), (**C**), and (**E**) Cell viability as measured using the CellTiter-Glo assay after treatment with **1A**, **1B**, or **1C**, respectively. (**B**) and (**D**) Protein levels of select cap-dependent transcripts after treatment with **1A** or **1B**, respectively. Proteins were detected via Western blot. (**F**) Inhibition of eIF4E S209 phosphorylation after treatment with **1C**. Proteins were detected via Western blot.

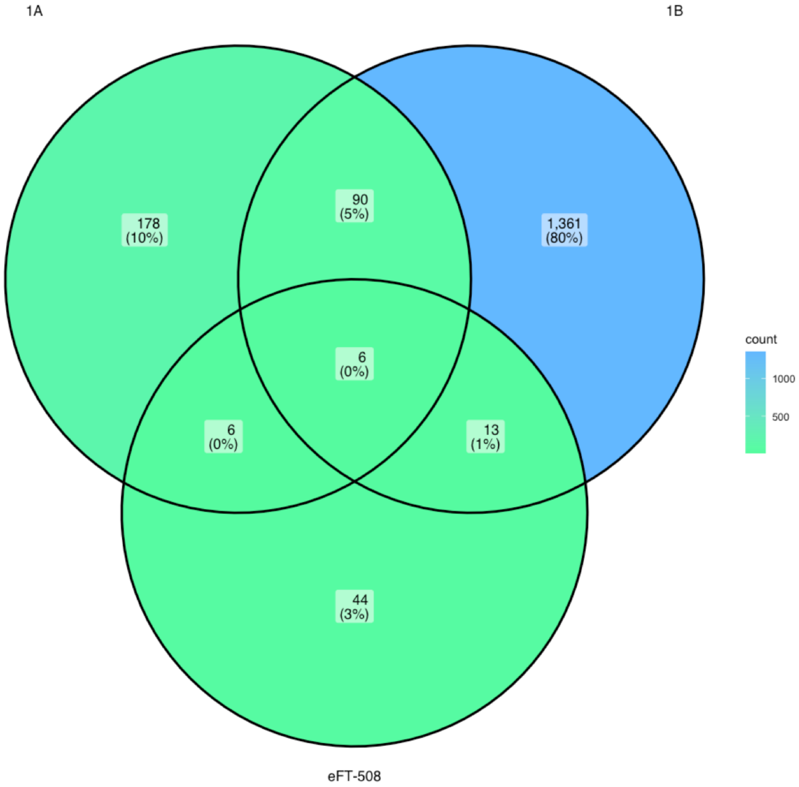



**Figure S3**: Venn diagram of overlapping genes with decreased TE following treatment with **1A**, **1B**, or **1C** (eFT-508).

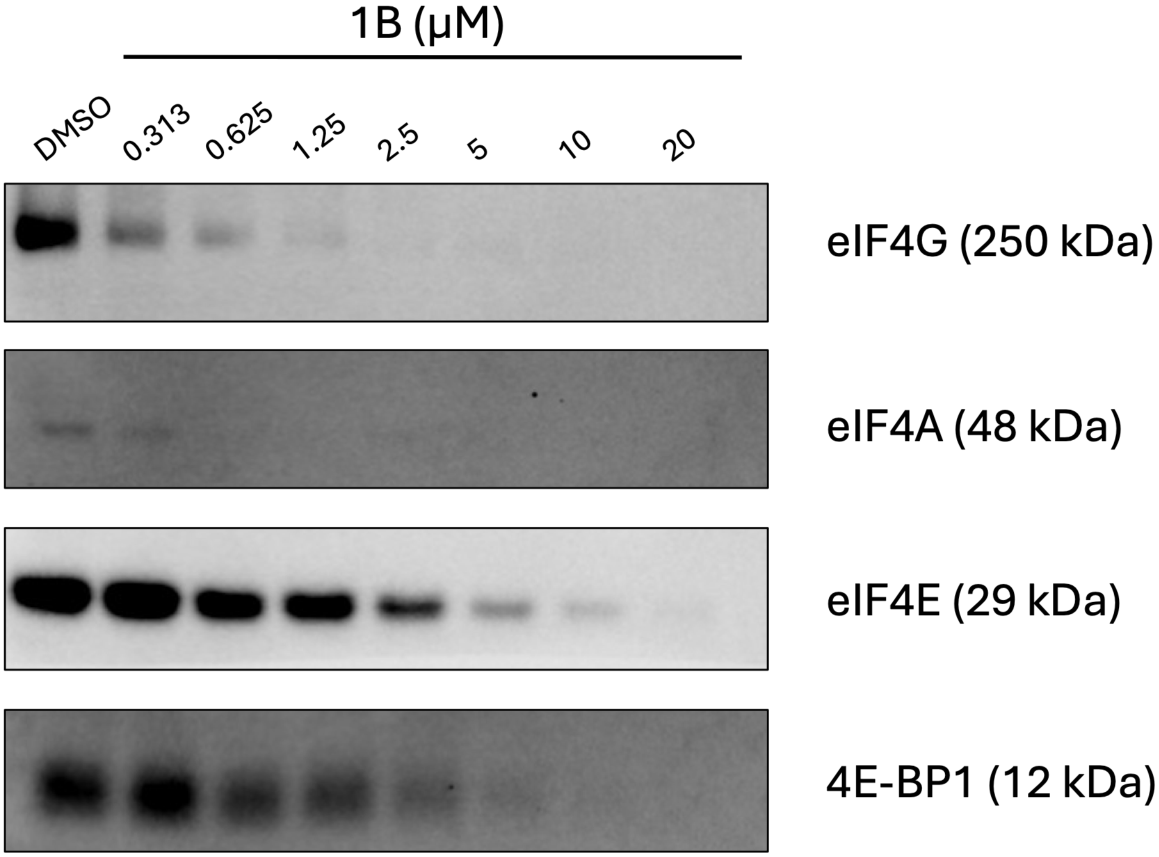



**Figure S4**: Measurement of eIF4F complex proteins after $m^7GDP$ affinity chromatography to enrich eIF4E and bound proteins after treatment with **1B** for 6 h in A2058 cells.

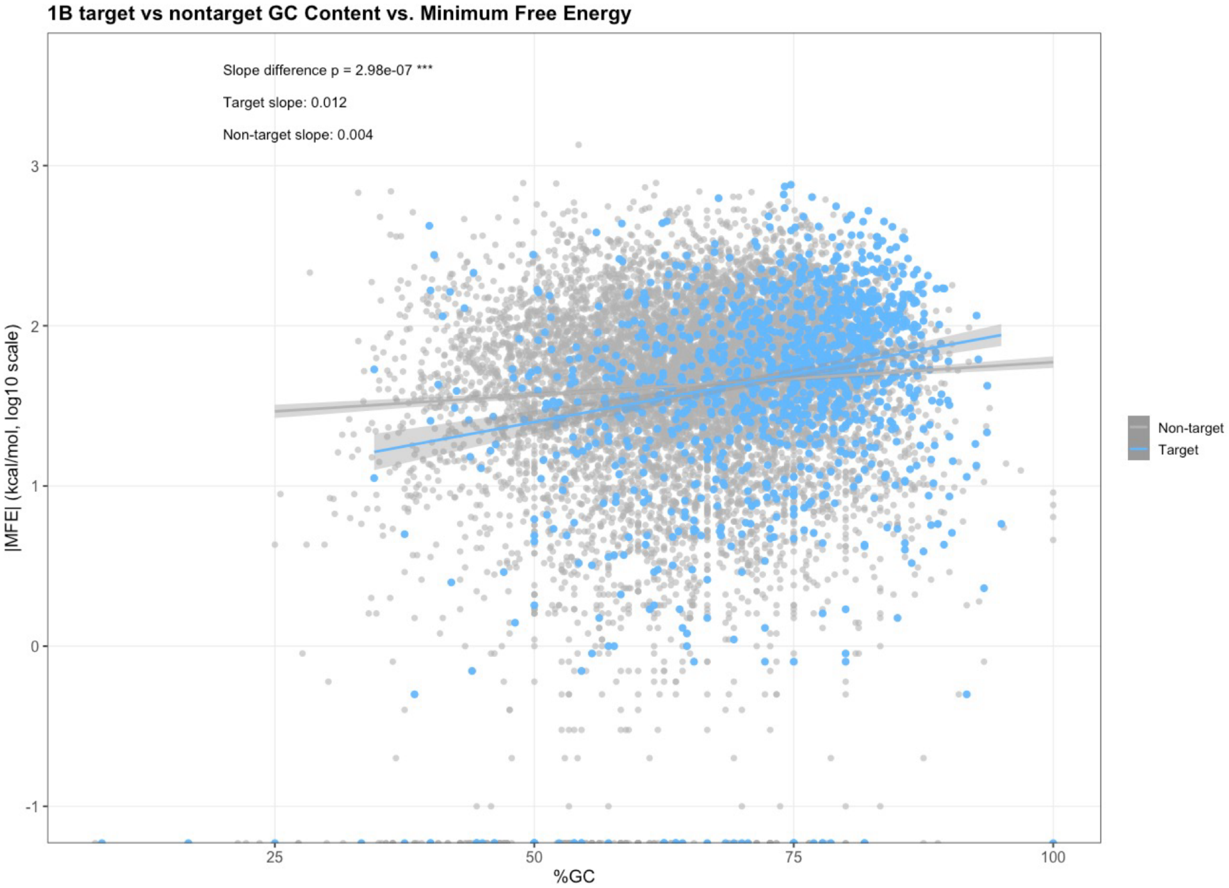


**Figure S5**: GC content vs. Minimum Free Energy (MFE) of **1B** target and non-target 5′ UTRs.

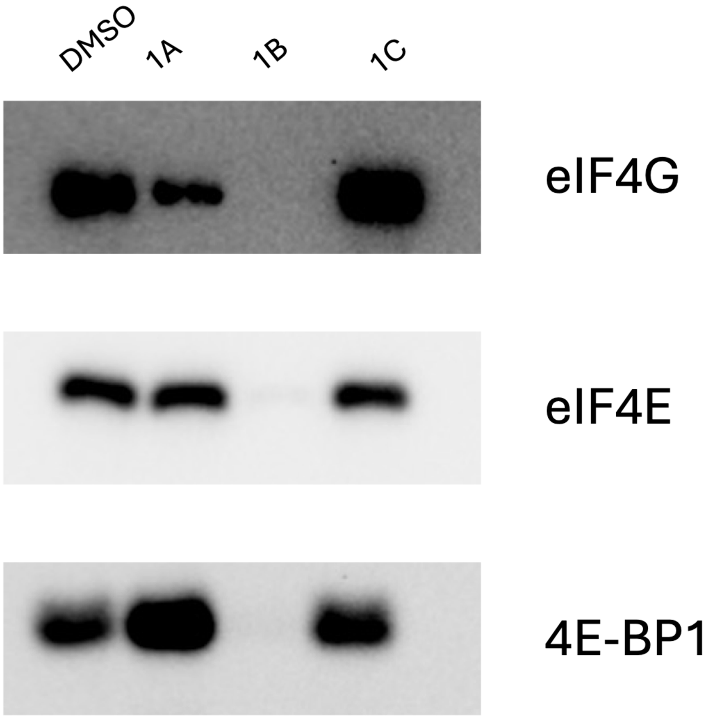


**Figure S6**: Measurement of eIF4F complex proteins after $m^7GDP$ affinity chromatography to enrich eIF4E and bound proteins after treatment with inhibitors for 6 h in A2058 cells.

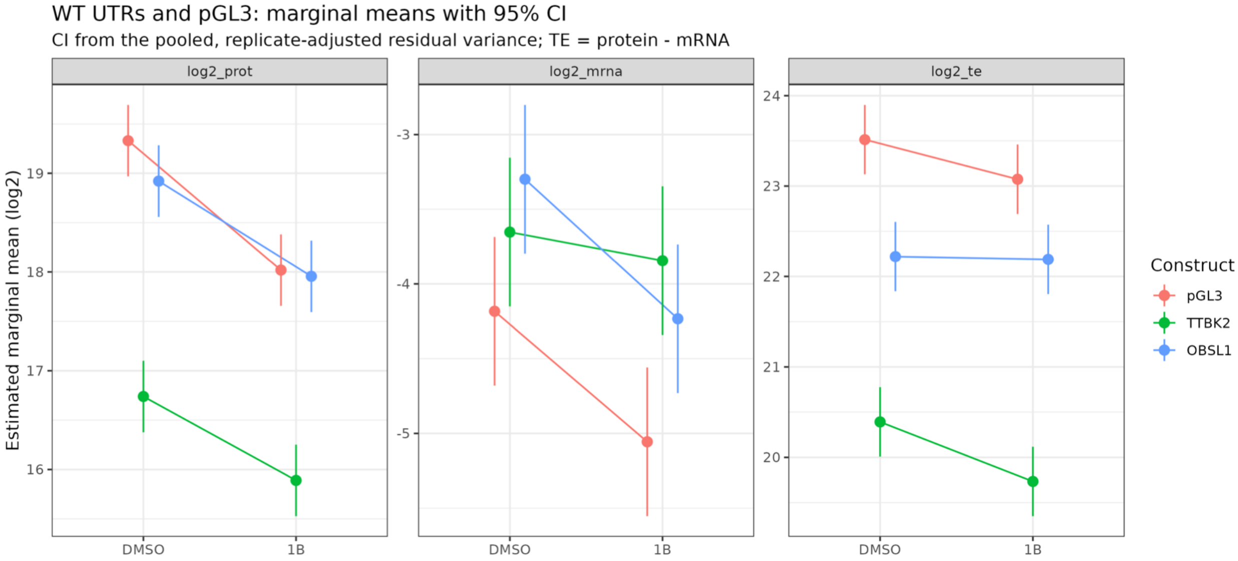


**Figure S7**: Translation efficiency of Firefly luciferase reporters with differing 5′ UTRs. Luciferase expression was normalized to Firefly luciferase mRNA levels. “prot” = luciferase luminescence signal; “te” = translation efficiency as determined by normalizing luciferase signal to mRNA levels measured by qPCR.

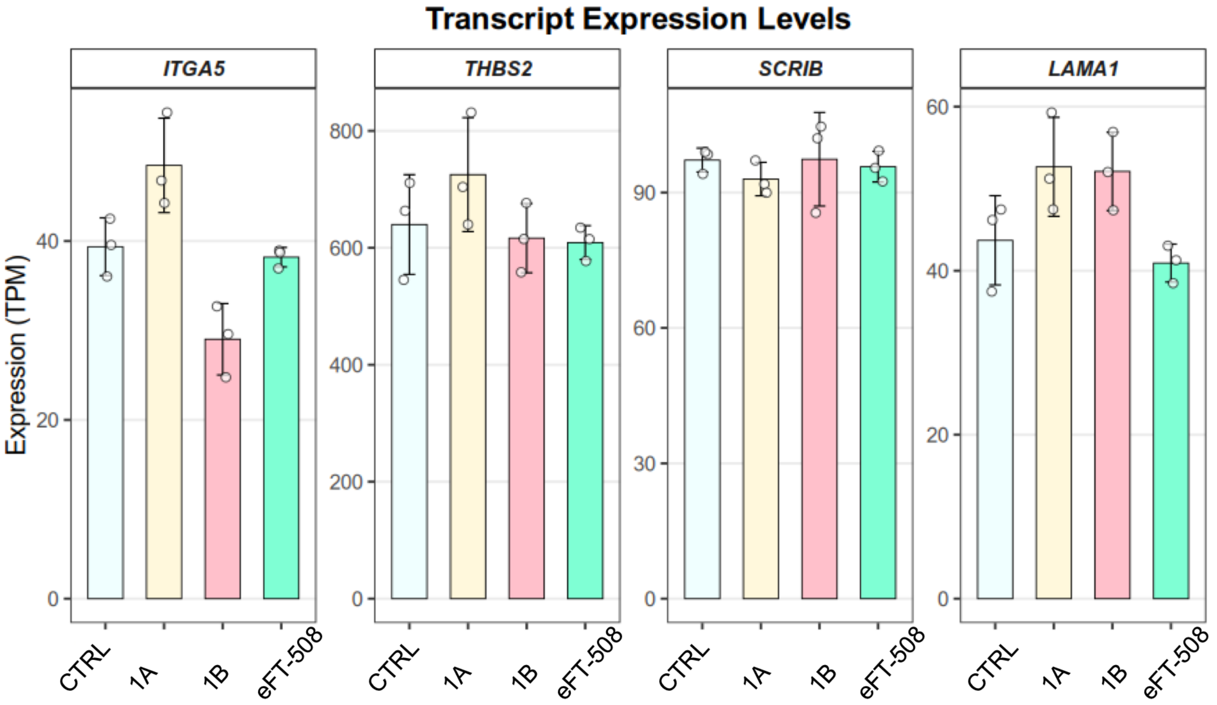


**Figure S8**: TPM counts of representative pro-migration transcripts.
